# Promera-2: few-shot antibody design with an open-source generative model

**DOI:** 10.64898/2026.12.23.776524

**Authors:** Bowen Jing, Ezra Erives, Assel Ismoldayeva, Samuel Sledzieski

## Abstract

Generative antibody design promises to enable the rapid exploration of therapeutic ideas, but open-source tools have trailed proprietary models in terms of experimental validation, capabilities, and reliability. We release Promera-2, a nanobody design pipeline that aims to substantially close this gap. Promera-2 consists of a co-folding model tailored for backprop-based design, inference scaling algorithms for sequence refinement, and techniques that optimize a principled tradeoff between design quality and diversity. In a broad experimental validation on therapeutically relevant targets, Promera-2 yielded hits on nearly all targets (15/17) with panels of only 24 designs, with a double-digit (13%) per-design hit rate. We demonstrate applicability to functional design objectives beyond binding by designing and validating a candidate partial agonist of the apelin receptor (APJ), a G protein-coupled receptor (GPCR).

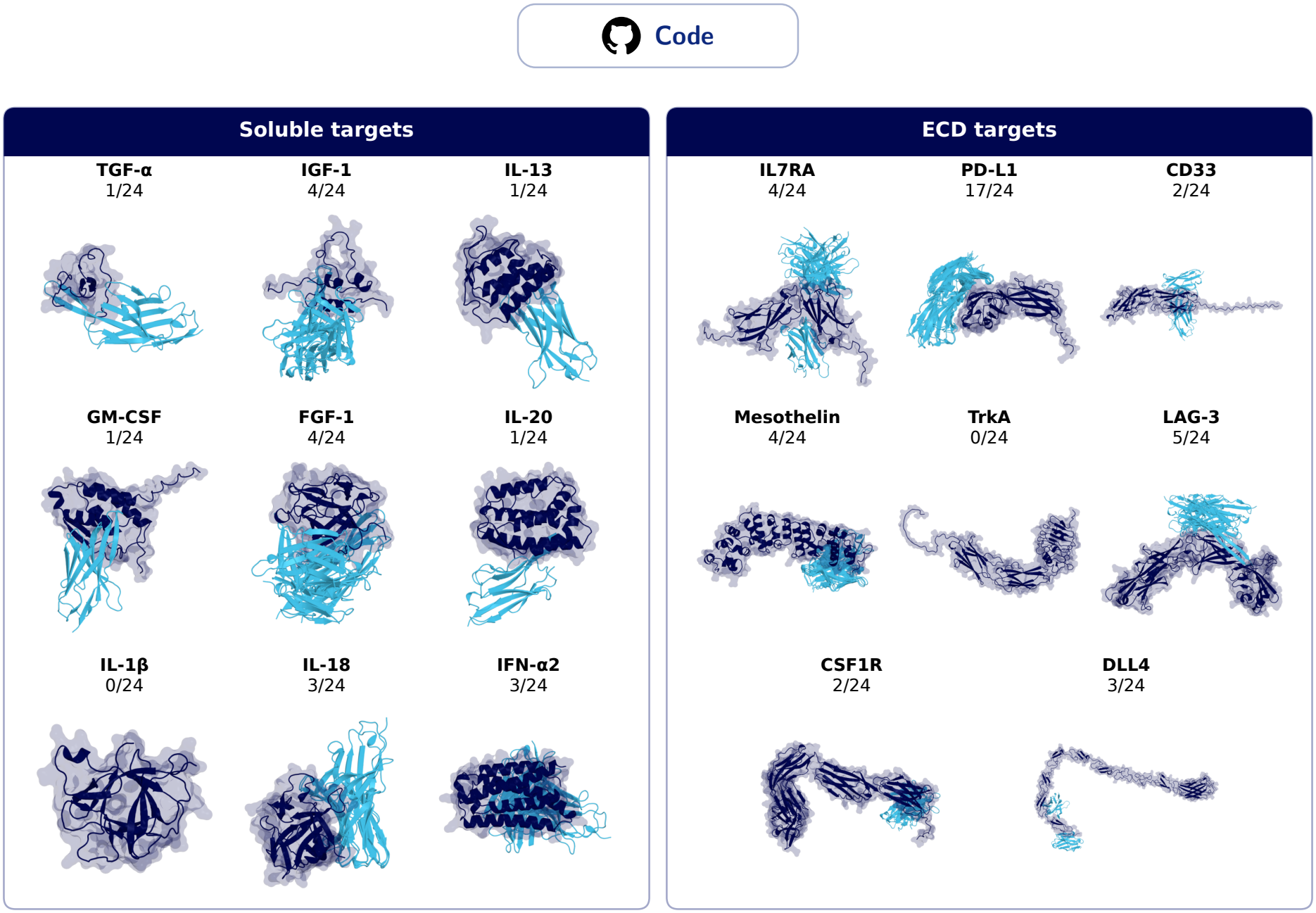

## Introduction

Generative models for antibody design have proliferated and matured over the last two years. Given only the target sequence, these models have been shown to yield binding hits *de novo* from computationally nominated designs, circumventing traditional antibody discovery workflows that take weeks or months. Due to the importance of antibodies as therapeutics, the field has attracted significant scientific and commercial interest, sustaining a rich and rapidly evolving ecosystem of models and tools [1–13].

A key threshold for the adoption of generative antibody design in drug discovery is reliably hitting a wide array of targets with modest experimental budgets, that is, with *few-shot* design. Closed-source models have reported high target success rates in this context [1, 3, 4]; however, similar levels of reliability have not yet been reported by open-source methods. The first generation of open-source methods yielded hits from designed libraries screened via pooled assays [5, 8], reducing some of the potential time savings over traditional discovery workflows. More recent methods have reported hits within a double-digit number of designs [6, 9], though these results have been revised [14] or were demonstrated on only a few targets [7, 9]. An open-source method that reliably hits a large set of targets via small computational panels, akin to what has been claimed for closed-source models, has yet to be reported.

Here we introduce Promera-2, a model for co-folding and single-domain antibody (VHH) design that significantly advances the open-source ecosystem towards the closed-model frontier. Promera-2 builds upon backpropagation-based design methods [15], which have been highly successful for minibinder design and underlie many existing open-source antibody design methods [7–10]. However, with the exception of ESMFold2 [9], these methods are still based on AlphaFold-Multimer [16], despite significant advancements in co-folding models in recent years. We trained a modern, AlphaFold 3-class co-folding model [17] with architectural choices tailored for backpropagation-based design, and systematically optimized a design protocol on this chassis. We introduce a sequence refinement technique that complements *de novo* design and maximizes the value of inference compute. Finally, we describe population-level refinement techniques to jointly optimize for both epitope diversity and *in silico* metrics of binding probability.

We experimentally evaluated Promera-2 as part of the BenchBench-NanobodyDesign benchmark [18], comparing it to five other open-source design methods on 17 targets. These targets span a range of therapeutically relevant proteins, split between soluble proteins and extracellular domains (ECDs) of membrane proteins. Testing only 24 sequences per target, Promera-2 yielded hits for 15 out of 17 targets, more than any other method. We open-source our method in hopes of broadly democratizing antibody design capabilities and enriching the marketplace of therapeutic hypotheses that benefit from generative design.

## Results

### Model architecture and training

Promera-2 is an AlphaFold 3-style co-folding model, with minor changes to the standard architecture and training recipe (Appendix A). It uses raw sequences, ESM-C embeddings, and optional multiple sequence alignment (MSA) features, a simplified Pairformer trunk with only triangle multiplication, and a diffusion module to sample structures conditioned on recycled Pairformer features. We trained Promera-2 on the PDB up to 31 December 2023 and 16.1M self-distillation monomers from OpenFold3 [19]. During training, we introduced synthetic interfaces from self-distillation monomers to reduce dependence on co-evolutionary signals. We evaluated Promera-2 as a co-folding model on 203 antibody–antigen complexes in CoFold Arena released in 2025 (Figure 1A). Promera-2 significantly outperformed the similarly sized ESMFold2 and approached the accuracy of larger, more recent models (OpenDDE [20] and Mol-1 [11]).

**Figure 1.**
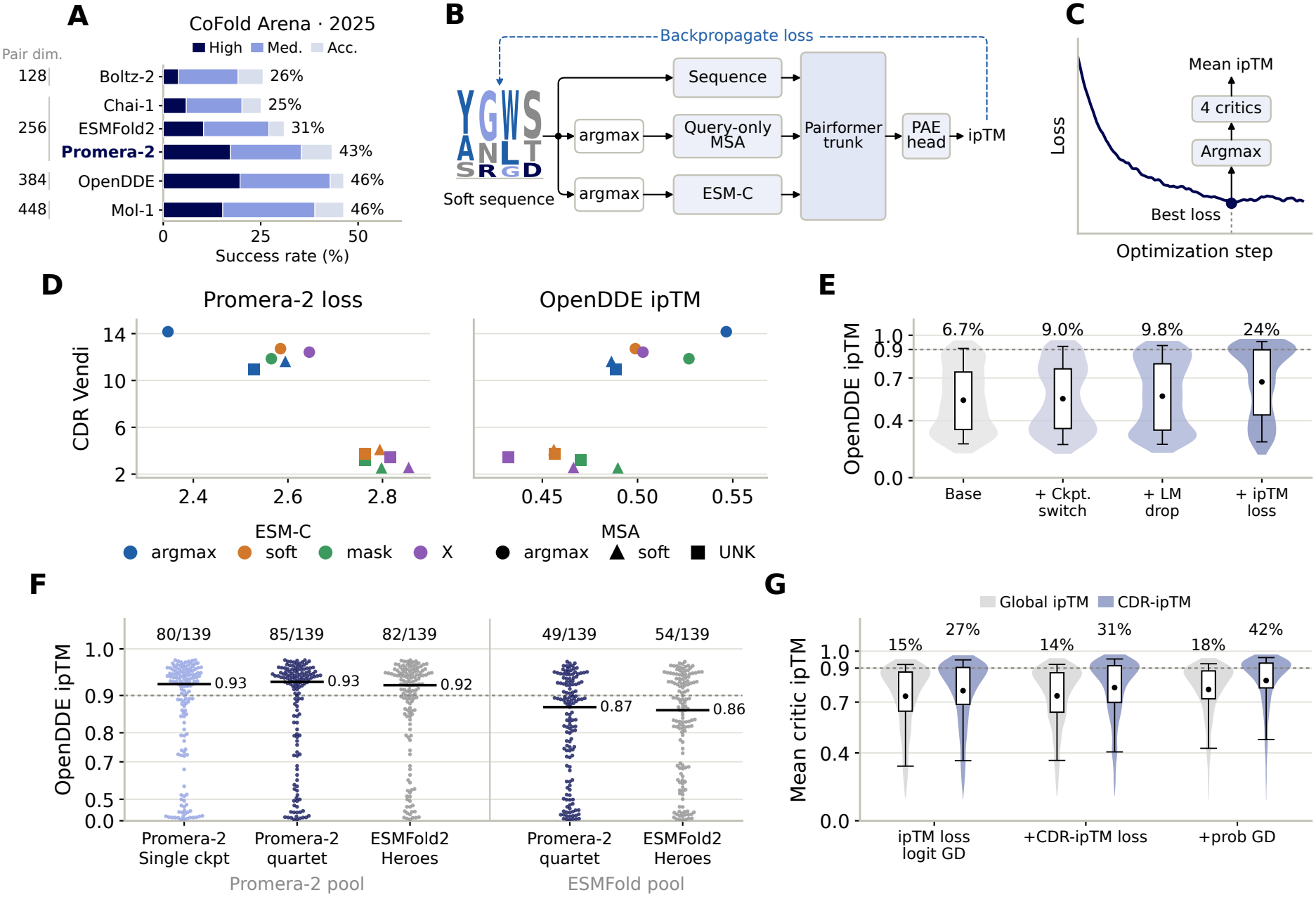
Building the Promera-2 design protocol. **(A)** Co-folding accuracy of Promera-2 compared to other models, evaluated on 203 antibody–antigen complexes released in 2025. All models are evaluated under CoFold Arena methodology. **(B)** Schematic of the Promera-2 model architecture. Our trunk PAE head reads directly from the trunk, allowing alignment-based losses for sequence optimization. **(C)** Schematic of the backpropagation-based design protocol. We take the sequence at the step with the lowest soft loss, discretize it by argmax, and report the mean ipTM from four Promera-2 critics. **(D)** Comparison of twelve different input encoding schemes in terms of CDR Vendi, Promera-2 structural loss, and OpenDDE ipTM summarized over 30 targets (16 trajectories from one fixed framework per target). **(E)** Improvements to the baseline design protocol measured in terms of OpenDDE ipTM of 480 design pairs (16 frameworks on 30 targets). **(F)** Selection and comparison of critics on Promera-2 and ESMFold2 design pools. From a pool of 16 sequences against each of 139 targets, each critic picks one design per target for *in silico* screening against the target with OpenDDE. **(G)** Further improvements to the design protocol measured by the final quartet of critics across 200 designs for each of eight targets.

To support backpropagation-based design, Promera-2 has two heads for predicting aligned error (PAE). The structure-conditioned head, common to all co-folding models, estimates PAE separately for each sampled structure. The trunk head, unique to Promera-2, predicts PAE directly from the pair representation without sampling any diffusion rollouts (Figure 1B). Unlike the sample confidence, the trunk confidence is fast, differentiable, and deterministic for a given sequence, making it well suited for design.

### Optimizing a backpropagation-based design protocol

To design VHHs using Promera-2, we began with a simplified version of the ESMFold2 design procedure [9]. Holding the framework regions fixed, we parameterize a distribution over amino acids at the complementarity-determining regions (CDRs) and optimize via backpropagation to reduce a structural loss (Appendix B.1). Each optimization step takes only the target and design sequence (no structures or MSAs) and uses a single forward pass through one checkpoint. We iterated on the design protocol using a validation set of 30 antigens and 16 VHH frameworks. For most experiments, we generated one design per target–framework pair (480 designs total) and, when applicable, used OpenDDE [20] ipTM as an orthogonal oracle for evaluating designs.

We first investigated how to represent the mutable residues at the model inputs. Promera-2 receives the design sequence at three entry points: the ESM-C embedding, a (query-only) MSA, and the residue-type embedding.^1^ The ESM-C and MSA embeddings can each mirror the soft sequence input (with gradients), carry an unknown token (X/UNK), or take the most probable amino acid at each position (argmax). The ESM-C embedding can also take <mask> tokens at the designed residues. We systematically explored each of the 12 combinations and found that passing the argmax to both ESM-C and the MSA embedding yielded optimal quality and diversity (Figure 1D). Starting from this baseline, we adopted checkpoint switching and ESM-C embedding dropout from the published ESMFold2 protocol [9] and replaced the distogram-based structural objective with ipTM from the trunk PAE head. These three changes increased the percentage of designs with OpenDDE ipTM above 0.9 from 6.7% to 24% (Figure 1E).

We selected scoring checkpoints from the Promera-2 training runs, holding the design checkpoints and pool fixed. We expanded our validation set to 139 targets and used each checkpoint or checkpoint set to nominate one candidate per target, for *in silico* “screening” with OpenDDE. Our final quartet of checkpoints, comprising two checkpoints from the main run and one each from independent runs, balances checkpoint spacing with *in silico* “hit” rate (OpenDDE ipTM*>*0.9). We then compared our quartet of scoring checkpoints to that used in ESMFold2 in nominating designs from our design pool and a comparable ESMFold2 design pool. The two ensembles performed similarly, with the Promera-2 design pool outperforming ESMFold2 under both selection methods (Figure 1F). We systematically study the ability of our ensemble to discriminate binders from nonbinders in retrospective evaluations in Appendix E.2.

Using the Promera-2 ensemble as the scoring oracle, we explored further modifications to the design protocol on a panel of eight targets.^2^ On an internal dataset, we observed that confidence restricted to CDR–target pairs (CDR-ipTM) better discriminated binders than whole-interface ipTM. Directly optimizing CDR-ipTM over amino acid probabilities [22], rather than their logits as in existing backpropagation-based design models [9, 15], increased the mean fraction of designs with CDR-ipTM above 0.9 from 27% to 42% (Figure 1G). The final design and refinement procedures are given in Appendix B.1.

### Inference-time scaling with backpropagation-based sequence refinement

Previous backpropagation-based design pipelines rely primarily on a sufficiently large initial design phase to obtain high-scoring designs [8, 9], in some cases adding inverse folding to obtain final candidates [10, 23]. Increasing the prevalence of promising designs within the resulting pool requires expensive independent resampling, an approach with diminishing returns over the course of a design campaign, and one which lacks any mechanism by which to improve existing designs. Although a number of refinement procedures have been proposed, including iterative folding and inverse folding [24–26], and agent-driven mutagenesis [27], we reasoned that there is significant value in a self-contained refinement procedure which both removes the need to depart from, and automatically improves with, a trusted base design model.

We asked whether the same design framework could improve confidence scores for existing designs. Extending an earlier approach [28], we update the logits of a starting sequence much as we do during design, using a sinusoidal temperature schedule that starts and ends near *T* = 0 (Figure 2A). We further branch the trajectory to explore more of the local folding landscape, and refer to Appendix B.1 for more detail.

**Figure 2.**
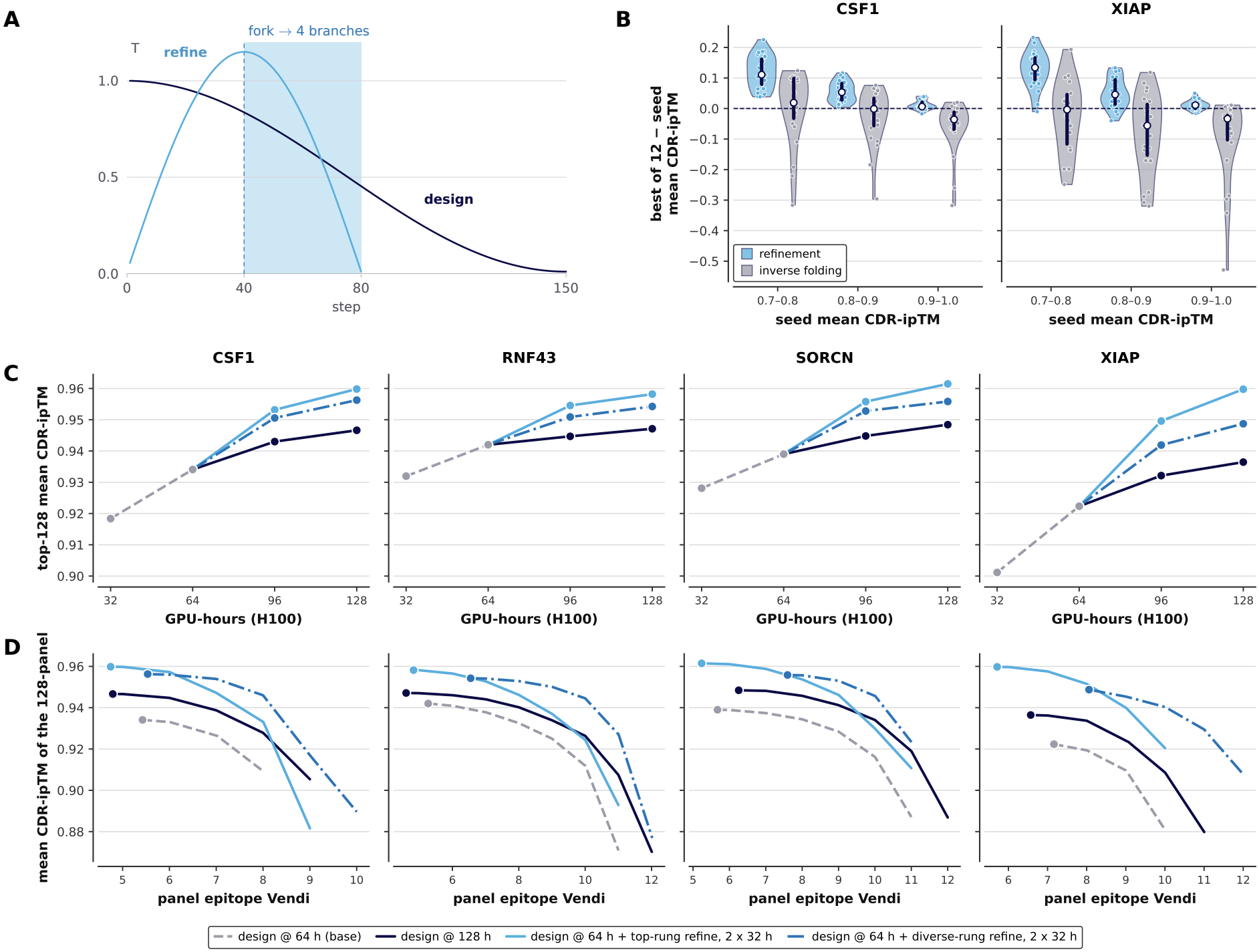
At matched compute, refinement outperforms design and expands the confidence-diversity frontier. **(A)** Temperature schedules of design (150 steps) and refinement (80 steps, forking into four branches at step 40). **(B)** Best-of-12 change in mean CDR-ipTM over the seed, for refinement (three trajectories of four branches) and SolubleMPNN inverse folding of the CDRs (12 sequences, temperature 0.1), from 25 cluster representatives per seed-score bucket for CSF1 and XIAP. **(C)** Mean CDR-ipTM of the top 128 designs against total H100 GPU-hours, continuing a 64-hour design pool with more design, top-rung refinement, or diverse-rung refinement. **(D)** Mean CDR-ipTM against epitope-overlap Vendi score of the selected 128-design panels at 128 GPU-hours.

We applied refinement to a random panel of designs from a 96-hour Promera-2 design campaign against CSF1 and XIAP, stratified by initial score. We found that refinement improved upon its starting design in nearly all cases, with gains decreasing monotonically in the starting score (Figure 2B). The best of 12 refined outputs exceeded its seed for 76–100% of seeds in every score bucket, with median gains in mean CDR-ipTM of 0.11–0.13 for seeds scoring 0.7–0.8 and of roughly 0.01 for seeds already above 0.9. As a baseline, we performed sample-matched inverse folding of the CDRs of the same starting seeds with SolubleMPNN (solublempnn_v_48_020) [29–31] and rescored the resulting sequences with the same four critics. Inverse folding improved upon its seed for only 13–70% of seeds, with median changes between +0.02 and −0.06, and gave the weaker best output for 78–100% of seeds.

### Population-level refinement improves quality-diversity tradeoffs

Running more independent design trajectories in parallel often yields diminishing returns in both confidence and diversity. Further, naive generation often disproportionately recapitulates epitopes, poses, and other geometric motifs present in the training data, which is undesirable both when explicitly seeking to target a more diverse collection of epitopes and when otherwise looking to decrease correlated, epitope-specific risk on the part of the design and scoring models.

Building on Promera-2’s design and refinement procedures, we therefore introduce **population-level refinement**, an iterative protocol in which an initial design phase is followed by repeated application of refinement to cluster-deduplicated subsets of the growing design pool. These subsets are obtained by selecting points along the Pareto frontier of design confidence with respect to a task-relevant notion of diversity. We thus realize a large and capable class of protocols that can continuously trade off confidence against diversity by varying the choice of diversity metric (e.g. epitope, pose, or surface coverage) alongside the refinement set selected on the Pareto frontier. In practice, we often take this diversity measure to be an epitope Vendi score, obtained as the Vendi score [32] of a select panel of designs with respect to a similarity kernel derived from a modified epitope Jaccard score (Appendix B.2).^3^

We evaluated population-level refinement using the epitope Vendi score across four targets, CSF1, RNF43, SORCN, and XIAP. For each, we ran an initial 64 GPU-hour design campaign and then spent a further 64 GPU-hours on continued design or two 32-hour rounds of refinement. For refinement, we used either the highest-confidence set on the frontier (top rung) or a more diverse set further along it (diverse rung). At matched compute, both refinement arms outperformed continued design on all four targets (Figure 2C). Relative to 128 hours of design, the mean CDR-ipTM of the top 128 designs was higher by 0.011–0.023 under top-rung refinement and by 0.007–0.012 under diverse-rung refinement, whereas the additional 64 hours of design themselves added only 0.005–0.014. The choice of rung used for refinement further modulated the tradeoff as intended (Figure 2D): refining the diverse rung gave up panel confidence at the high-confidence end of the frontier, but gained across the more diverse half.

### Few-shot design campaigns against diverse therapeutic targets

We evaluated Promera-2 on 17 therapeutic targets selected for BenchBench-NanobodyDesign [18], spanning soluble proteins and extracellular domains. For each target, we allocated 192 GPU-hours, half to design and half to four rounds of population-level refinement. The resulting CDR-ipTM vs epitope diversity Pareto frontiers are shown in Appendix C.1, Figure 8. From these frontiers, we selected two 24-design panels for validation: the panel with the highest mean CDR-ipTM (“Top 24”),^4^ as well as the panel with a CDR-ipTM penalty of 0.01 (“Diverse 24”). We experimentally tested the union of these panels via surface plasmon resonance (SPR) as part of BenchBench-NanobodyDesign [18];^5^ see the benchmark manuscript for all experimental details and criteria for calling binders. We compare the design pools and selected panels of Promera-2 and six other design methods in silico in Appendix E.1, including OpenDDE-v2 [12], which was released during the benchmark and was therefore excluded from the experimental comparison.

During these campaigns, we observed that Promera-2 would occasionally produce “mirror designs,” whose trunk confidence and distogram were compatible only with inverted VHHs or targets (Appendix B.4). We were able to pre-filter panels for IL7RA and TrkA; the remaining panels included up to six affected designs (Appendix C.5). The designs flagged by the diffusion check did not bind and could have been prospectively excluded. All reported results in the sequel include “mirror designs” in the denominator.

The Top 24 panels yielded 55 binders out of 408 designs (13.5%) and hit 15 of 17 targets (Figure 3A). Despite the mean CDR-ipTM being only 0.01 lower, the Diverse 24 panels yielded substantially fewer binders (33/408, 8.1%), although a single target, PD-L1, accounted for the majority (14/22) of this gap. Across targets, mean CDR-ipTM was poorly predictive (Figure 3E) of success rate; however, the slight global drop from Top 24 (excluding PD-L1) to Diverse 24 is consistent with a linear fit on either set of panels.

**Figure 3.**
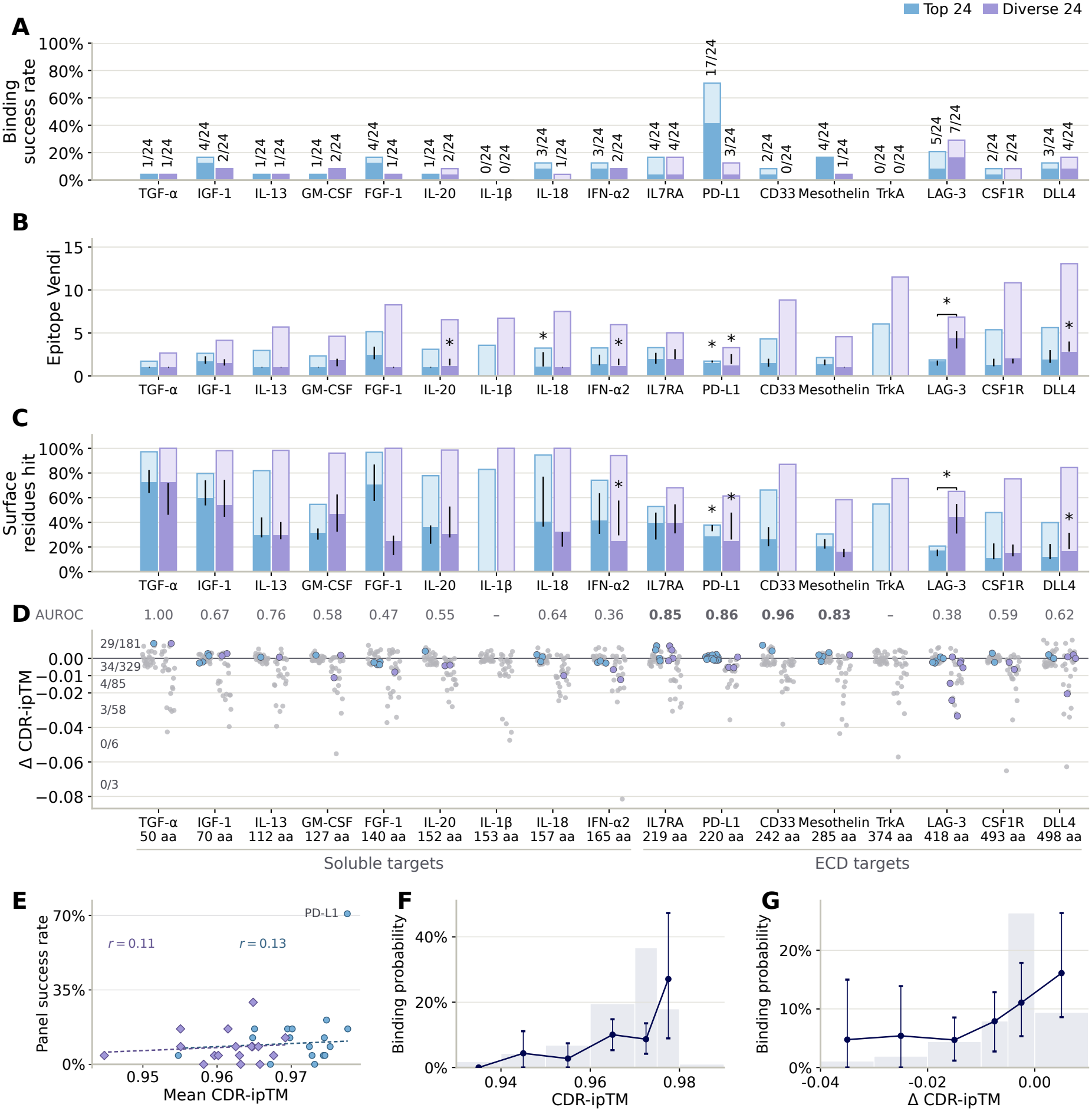
Experimental binding across 17 targets. **(A)** Binding success for the Top 24 and Diverse 24 panels. Darker segments show high-confidence binders. **(B)** Epitope Vendi of each sent cohort (full bars) and its binders (dark shading). Lines span the central 90% of random equally sized subsets of the same cohort. Asterisks indicate if the binder Vendi score is below this range. Brackets mark targets where Diverse 24 binders attained a higher epitope Vendi score than the indicated Top 24 range. **(C)** Percentage of modeled target surface residues covered by each cohort, with similar annotations. **(D)** ΔCDR-ipTM of designs in all panels (relative to the Top 24 mean). The AUROC above each target reports binder discrimination over the union of both panels (bold if significant). **(E)** Panel mean CDR-ipTM versus binding success rate. Dashed lines show linear fits. The Top 24 fit excludes PD-L1. **(F, G)** Calibration curves for CDR-ipTM and ΔCDR-ipTM, pooling unique designs across both panels. Gray bars show design density. Points show observed binding rates, with 95% intervals from resampling targets.

To analyze the impact of panel selection on epitope diversity, we calculated the epitope Vendi score (Appendix B.2) of both the panels and their experimental binders, using the Promera-2 consensus epitopes (Figure 3B). For all targets, the tested Diverse 24 panels covered more effective epitopes (mean 6.8 vs. 3.4) than the Top 24 panels. The mean effective epitope count among experimental binders was only slightly higher (1.34 vs. 1.27). Among targets with at least two Top 24 binders, only LAG-3 yielded significantly more bound epitopes than would be expected from the Top 24 pool. Similar trends were observed for the percentage of surface residues hit by nominated and binder panels (Figure 3C).

To better understand why increased panel diversity did not uniformly translate to increased diversity among binders, we plot each design relative to the mean CDR-ipTM of the target’s Top 24 panel (ΔCDR-ipTM, Figure 3D). On average and by construction, the Diverse 24 panel mean was only 0.01 below that of the Top 24 panel; however, this was attained by allocating a significant fraction of samples to lower score tiers. In the calibration curve (Figure 3G), a penalty greater than 0.01 was associated with a drop in the observed binding rate from 10%–15% to ≈5%. Hence, the results suggest that Diverse 24 panels attain higher diversity via the inclusion of designs that, although only marginally lower-scoring, are less likely to bind, and hence do not contribute to binder diversity.

To examine binder diversity in more detail, we plotted “epitograms,” or heatmaps of predicted epitopes, for each target (Appendix C.4).^6^ The epitogram for LAG-3 provides an ideal illustration of how panel selection can broaden the epitope coverage of hits (Figure 4). Clustering the consensus epitopes of the 39 unique designs produced four groups, only one of which was represented in the Top 24 panel. In contrast, the Diverse 24 panel sampled all four groups and yielded hits in three.

**Figure 4.**
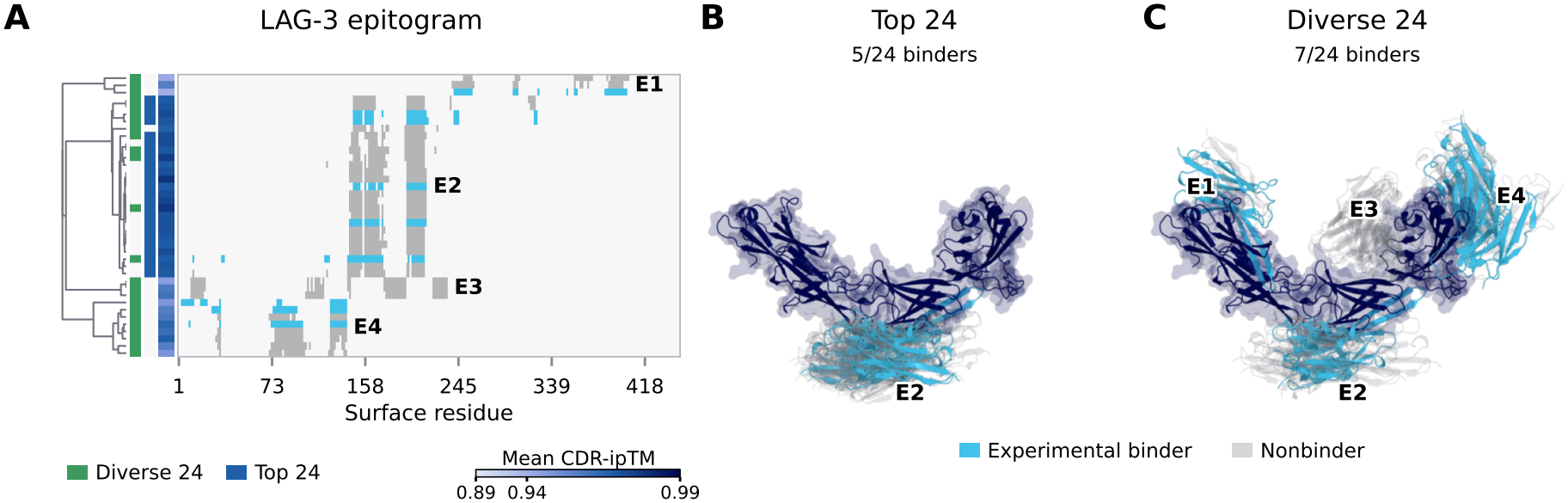
Epitope diversity of the LAG-3 panels. **(A)** Consensus footprints of the 39 unique LAG-3 designs, clustered into groups E1–E4. **(B, C)** Predicted Mol-1 poses of the LAG-3 designs.

### A candidate partial agonist of the apelin receptor

A key appeal of generative antibody design is the potential ability to target complex functional mechanisms beyond binding. In particular, there is considerable therapeutic interest in the design of molecules that functionally modulate G protein-coupled receptors (GPCRs) [33]. Among nanobodies raised by immunization, nearly all that compete with a GPCR’s natural ligand are antagonists [34]. Recent studies have reported computationally designed GPCR agonist antibodies [35–37] from proprietary models. We therefore explored if Promera-2 could design a similar agonist antibody. We targeted the apelin receptor (APJ), a therapeutically relevant GPCR for which, to our knowledge, no *de novo* VHH agonist has been reported [38]. This receptor is an appealing case study because of the known structures of a pair of VHHs, the antagonist JN241 (PDB 6KNM [39]) and the agonist JN241-9 (PDB 9LR1 [40]), differing only by a single CDR3 tyrosine insertion in JN241-9 that reaches deep into the apelin binding pocket [40] (Figure 5A). The Promera-2 training set includes the antagonist-bound structure, but not the agonist-bound structure.

**Figure 5.**
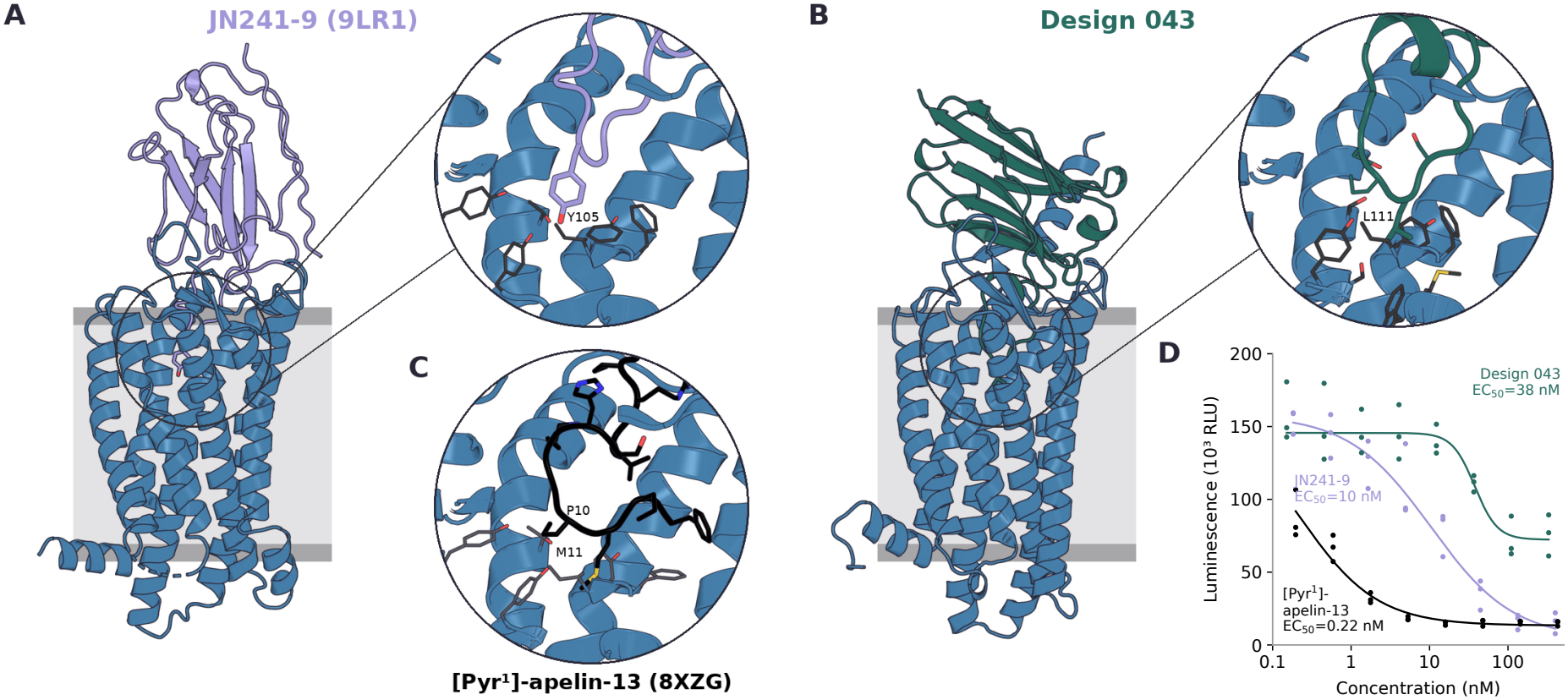
A candidate partial agonist of the APJ receptor. **(A)** Experimental structure of APJ bound to known agonist JN241-9 (PDB 9LR1 [40]). **(B)** ESMFold2-predicted complex of APJ and Design 043 (evergreen). **(C)** Experimental structure of [Pyr^1^]-apelin-13 (black) bound to APJ (PDB 8XZG [41]). **(D)** Confirmation dilution series in APJ-expressing cells. Points show the three individual wells at each concentration. Lines show four-parameter logistic fits, with fitted EC_50_ values. Published cAMP EC_50_ values are 36 nM for JN241-9 [39] and 0.21 nM for [Pyr^1^]-apelin-13 [42].

**Figure 6.**
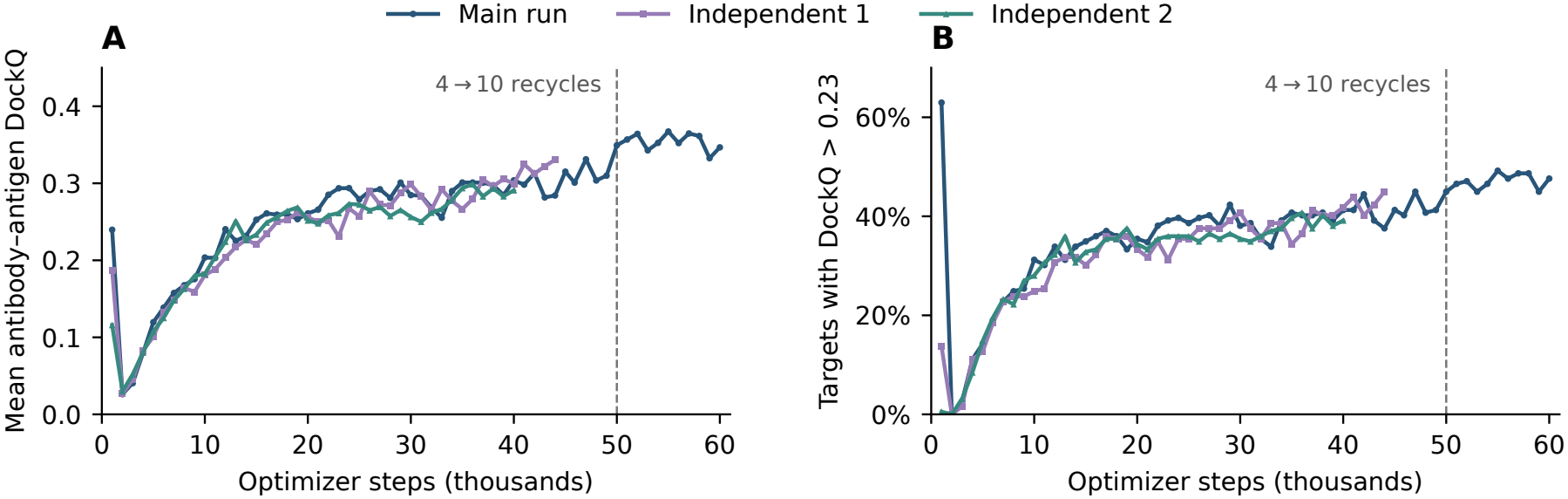
Antibody–antigen validation during Promera-2 training. **(A)** Mean per-target antibody–antigen DockQ on the validation set. **(B)** Fraction of evaluable targets with mean antibody–antigen DockQ above 0.23.

**Figure 7.**
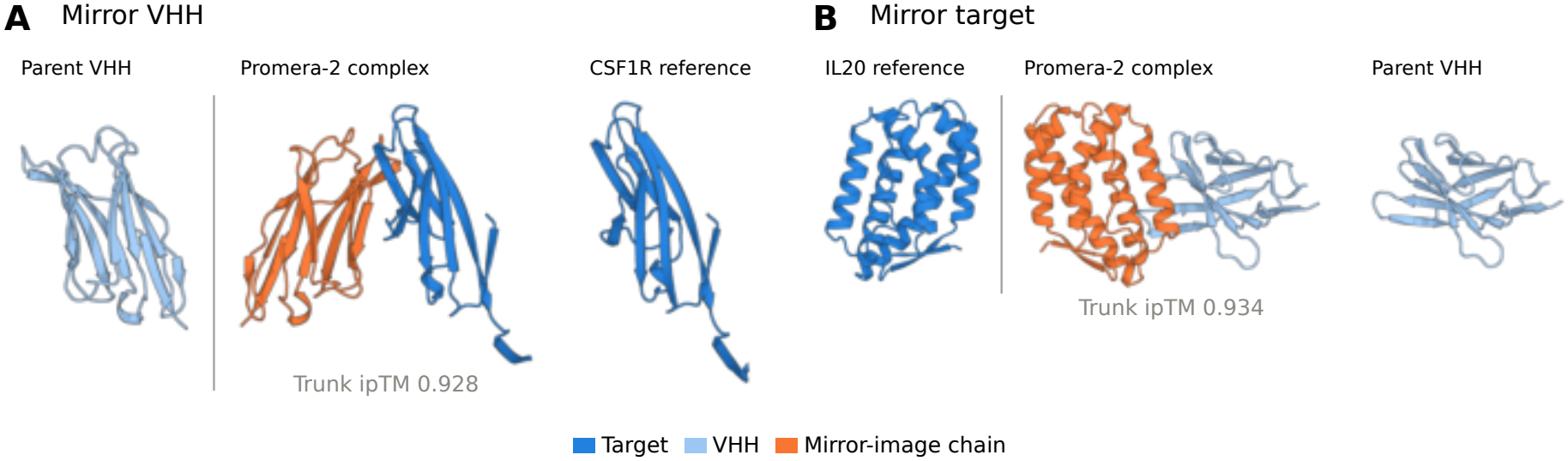
Mirror-image VHH and target predictions from Promera-2.

**Figure 8.**
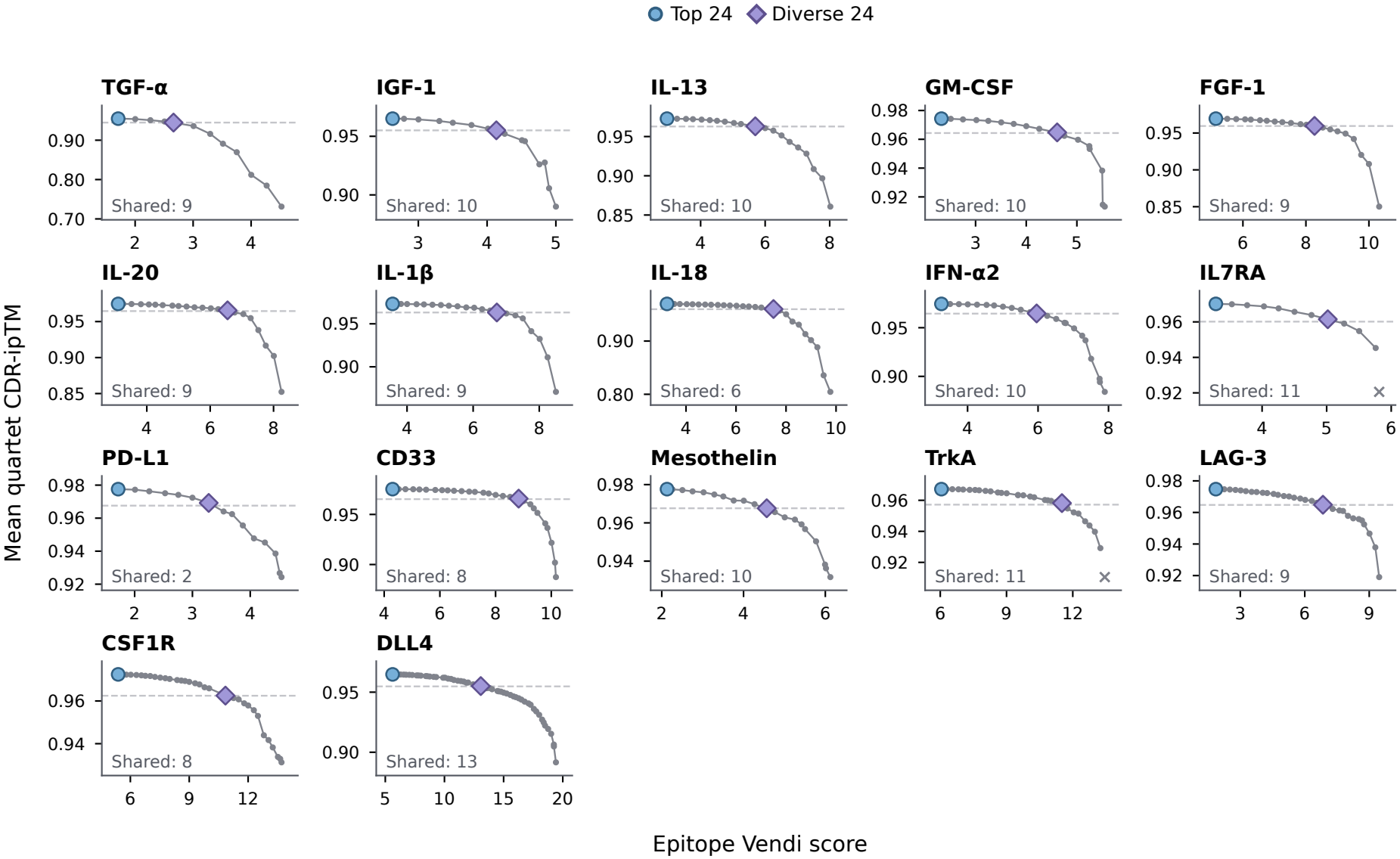
Selection frontiers for the 17 campaign targets.

We designed VHHs against full-length human APJ, targeting the 38 receptor residues that contact JN241-9. From 228 initial designs and 968 refined variants, we selected 89 for testing, none of which shared more than six identical CDR residues at matching IMGT positions with either JN241 or JN241-9. We favored deep CDR3 insertion, high mean CDR-ipTM, and agreement between ESMFold2 and Boltz-2 poses (Appendix D).

We expressed, purified, and screened 88 of the 89 designs in a cAMP detection assay, in which APJ activation inhibits cAMP production and reduces luminescence (Appendix D). From a single-concentration screen, we selected eight designs with positive signals (lower luminescence) for a dilution series, and then retested two promising designs in triplicate, along with JN241-9 and the reference agonist [Pyr^1^]-apelin-13. One of these, Design 043, reduced luminescence in a concentration-dependent manner (Figure 5D). In particular, its luminescence signal fell by 52%, with an apparent EC_50_ = 38 nM. The known agonist JN241-9 reduced luminescence by 90%, with an apparent EC_50_ = 10 nM. Hence, the functional effect of Design 043 is consistent with partial agonism; however, since we did not measure binding to APJ or establish whether the response depended on APJ, we describe Design 043 as a candidate partial agonist.

## Discussion

Promera-2 advances the open-source ecosystem for generative antibody design towards reliable hit generation within small experimental budgets. We attribute the bulk of our performance improvement over previous methods [18] to (1) direct optimization of confidence scores predictive of binding, rather than fallback proxies imposed by model architecture; and (2) sequence refinement algorithms that provide greater returns on compute spent compared to sampling additional designs. These point to continued directions of development in finding better metrics, and differentiable ways of evaluating them; and in judiciously allocating compute to different phases or models of a design campaign. Additionally, while here we filtered designs using only Promera-2 checkpoints, combining with other co-folding models can likely further improve success rates.

We note limitations of both our study methodology and the design pipeline. Although we tested for binding and took care to avoid false positives [18], we did not assay binding at multiple concentration points and therefore do not report affinities. We also did not attempt to control for or measure other properties that are essential to antibody drug discovery, such as developability. At the methodological level, our diverse panel selection was largely unsuccessful in increasing epitope coverage beyond the naïve pool. Despite these caveats, Promera-2 is the first open-source model to report reliable hits on a wide panel of targets and functional results consistent with GPCR agonism. As such, we provide a foundation on which the scientific community can own the tools that allow for rapid exploration of molecular and therapeutic ideas.

**Figure 9.**
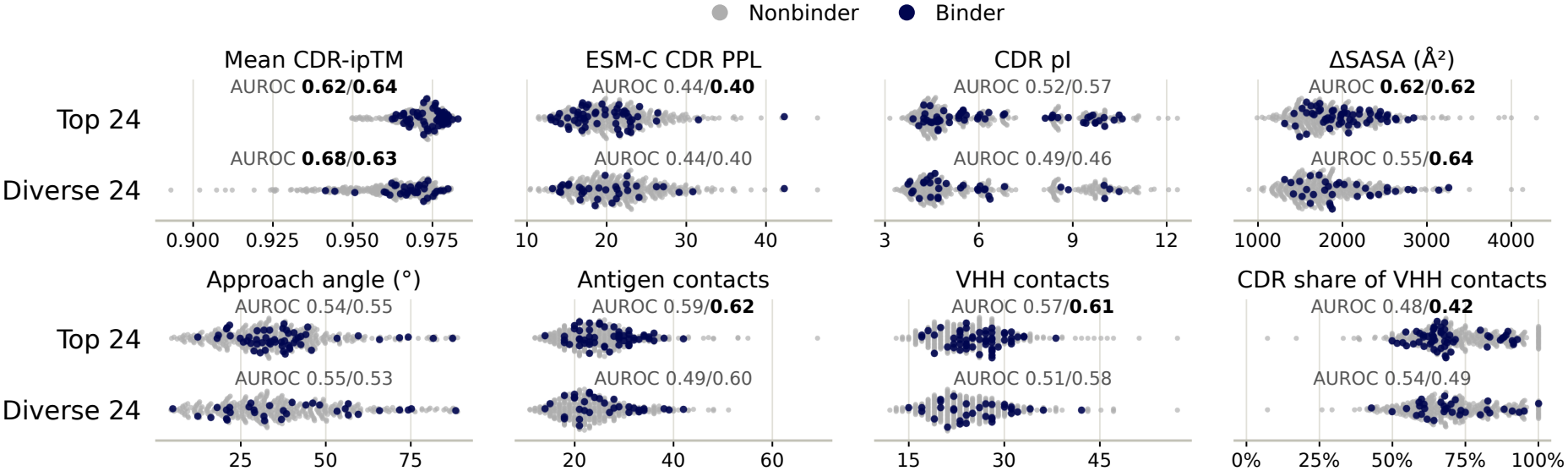
Sequence and geometry statistics of the tested designs, pooled across targets. For each set of panels, we assessed how well each metric distinguished binders from nonbinders within targets and across the pooled cohort. Bold values indicate significant AUROCs (two-sided, unadjusted *p <* 0.05 from permutations within targets or across the cohort, respectively).

**Figure 10.**
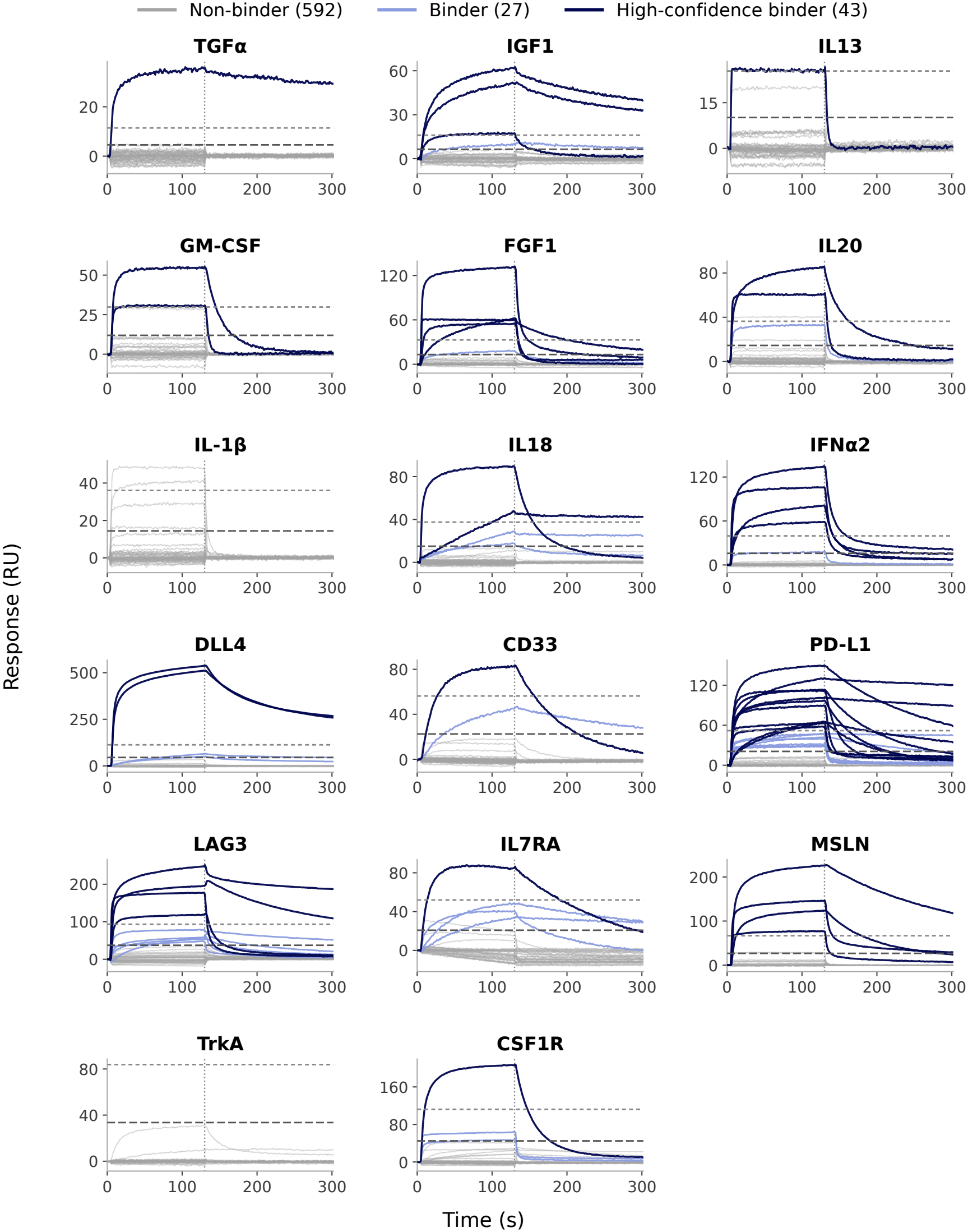
SPR sensorgrams for the 662 unique Promera-2 designs in Top 24 and Diverse 24. Each curve is one design measured at 1 *µ*M antigen. Designs shared by both panels are shown once, giving 35–46 traces per target. Colors indicate the experimental binder calls. Horizontal long and short dashes mark the binder and high-confidence response cutoffs, respectively. Vertical dotted lines mark the start of dissociation, and response axes are scaled independently for each target.

**Figure 11.**
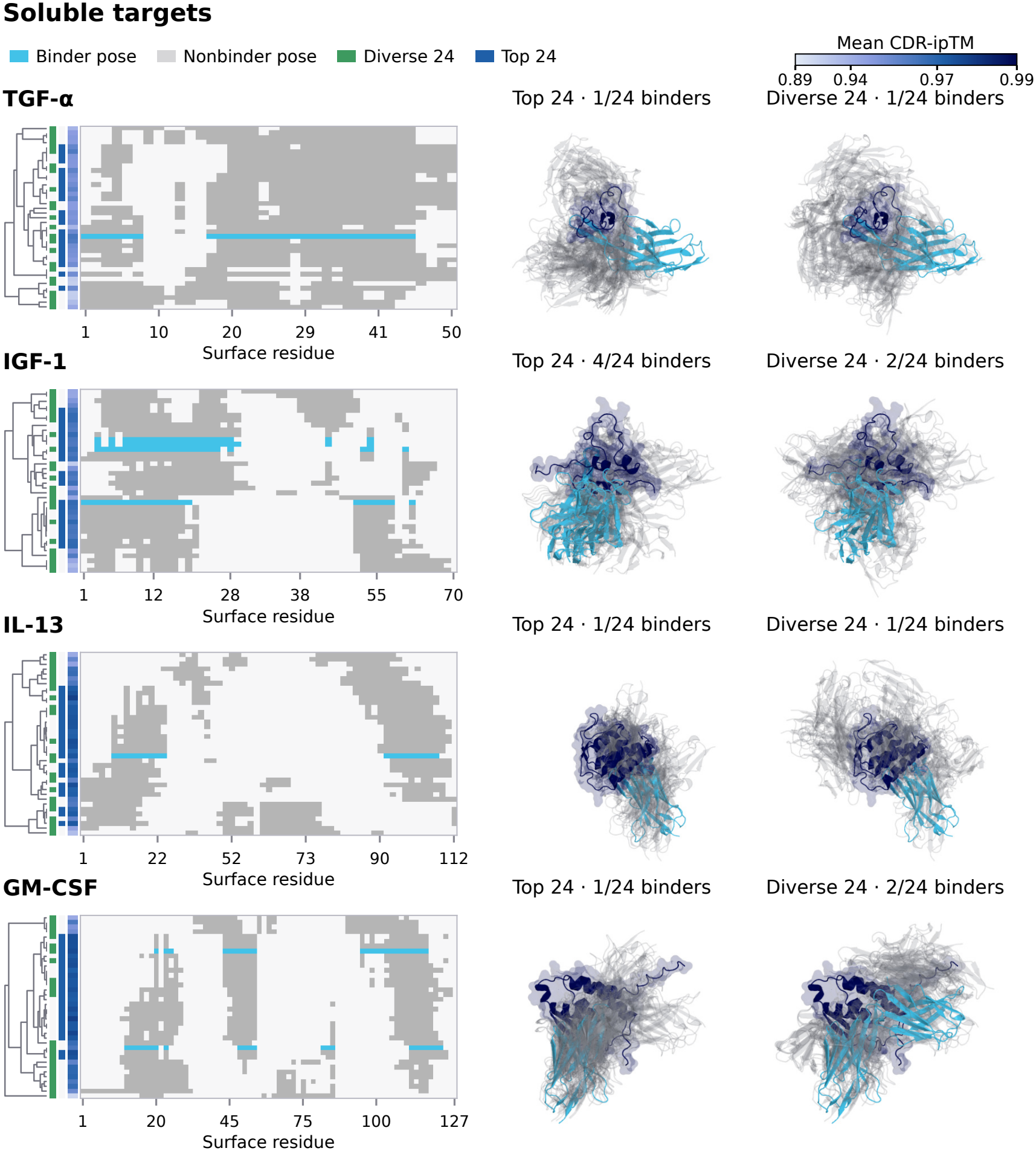
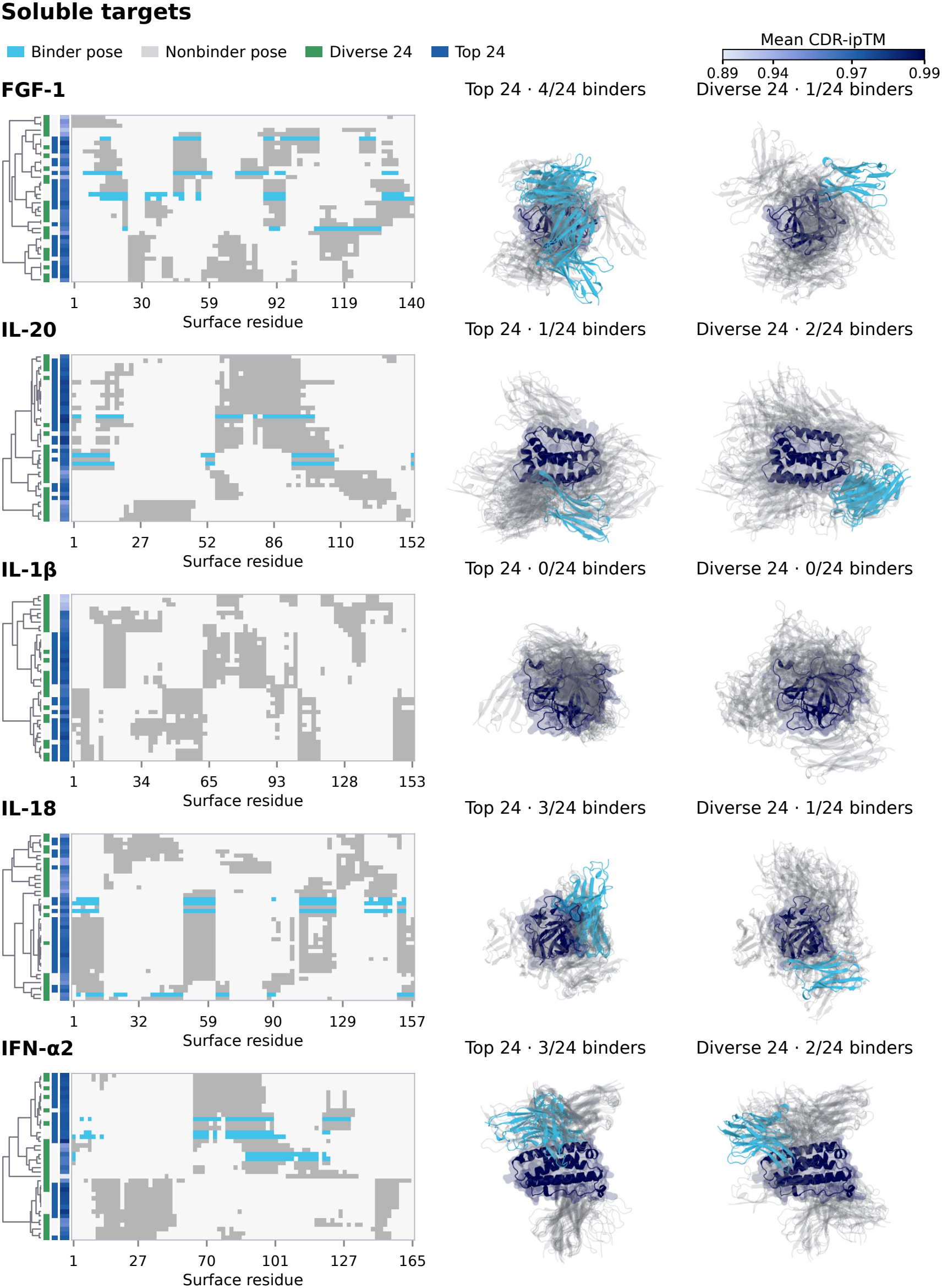
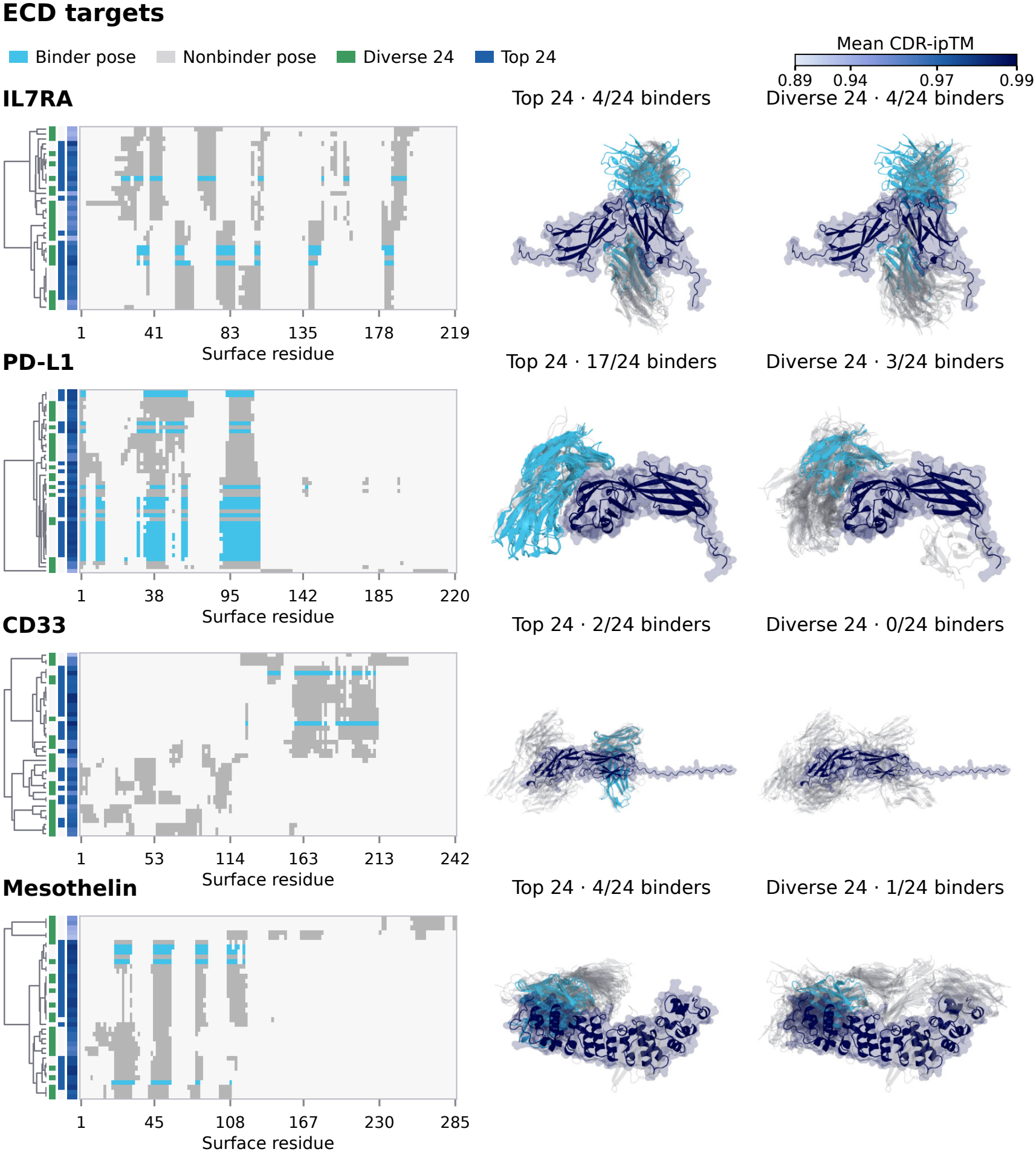
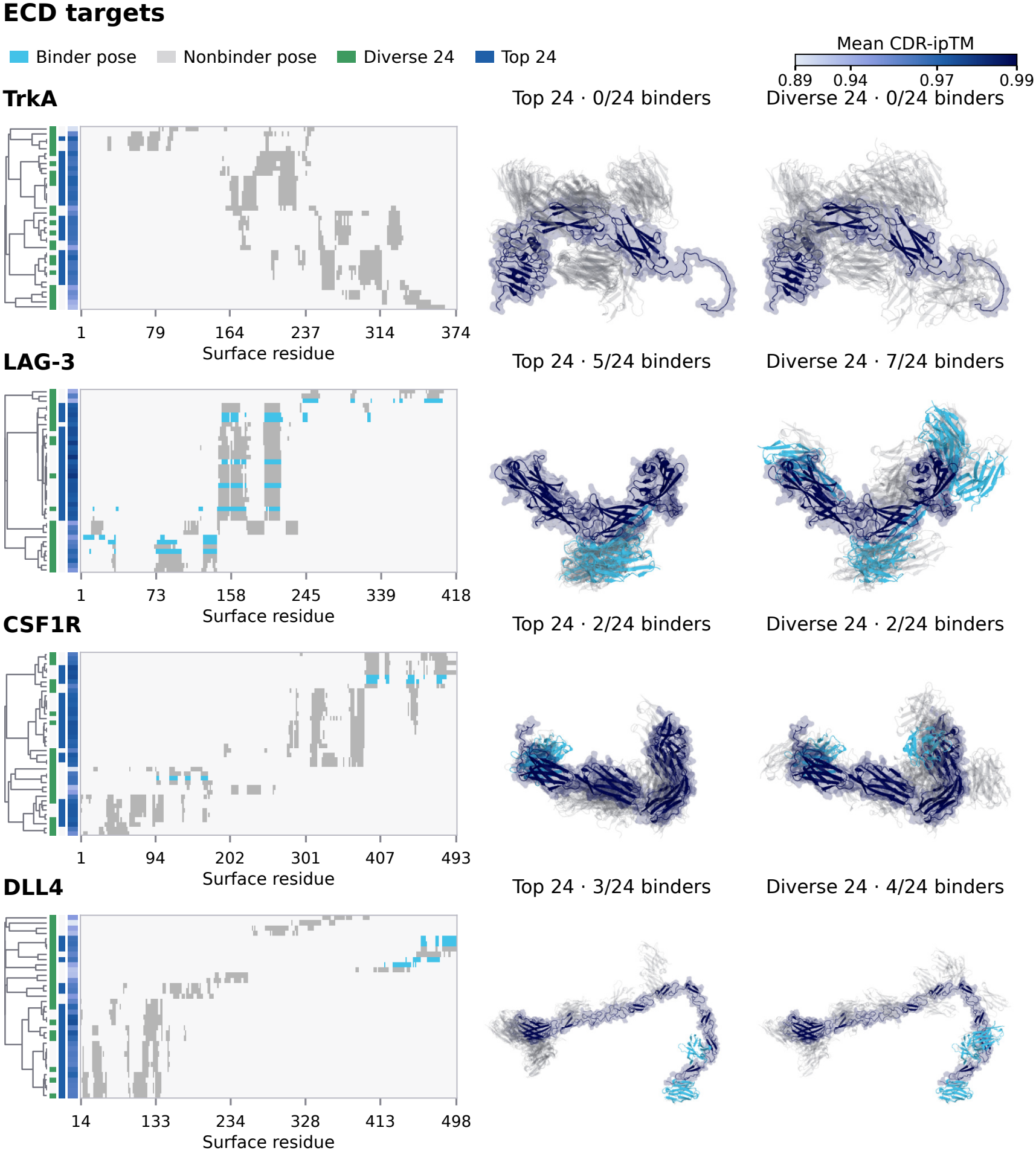
Epitograms and predicted poses for the 17 campaign targets. Each epitogram shows the unique designs in the union of Top 24 and Diverse 24 against the modeled target surface residues in sequence order. A cell is marked when at least three of the four Promera-2 scoring checkpoints include that residue in the design’s footprint based on their trunk distograms. Cell colors indicate experimental binding calls. The three strips at left show Diverse 24 membership, Top 24 membership, and mean CDR-ipTM. Rows are clustered by average linkage on one minus the epitope overlap coefficient (Appendix B.2). The adjacent renders show Mol-1 poses superposed on a shared target reference using the C*α* atoms of each design’s Promera-2 consensus epitope. We used the released design crop as the reference, or a shared Mol-1 antigen when the crop sequence differed from the co-folded sequence. Experimental binders are cyan and nonbinders are transparent gray. Counts give binders over designs tested in each cohort.

**Figure 12.**
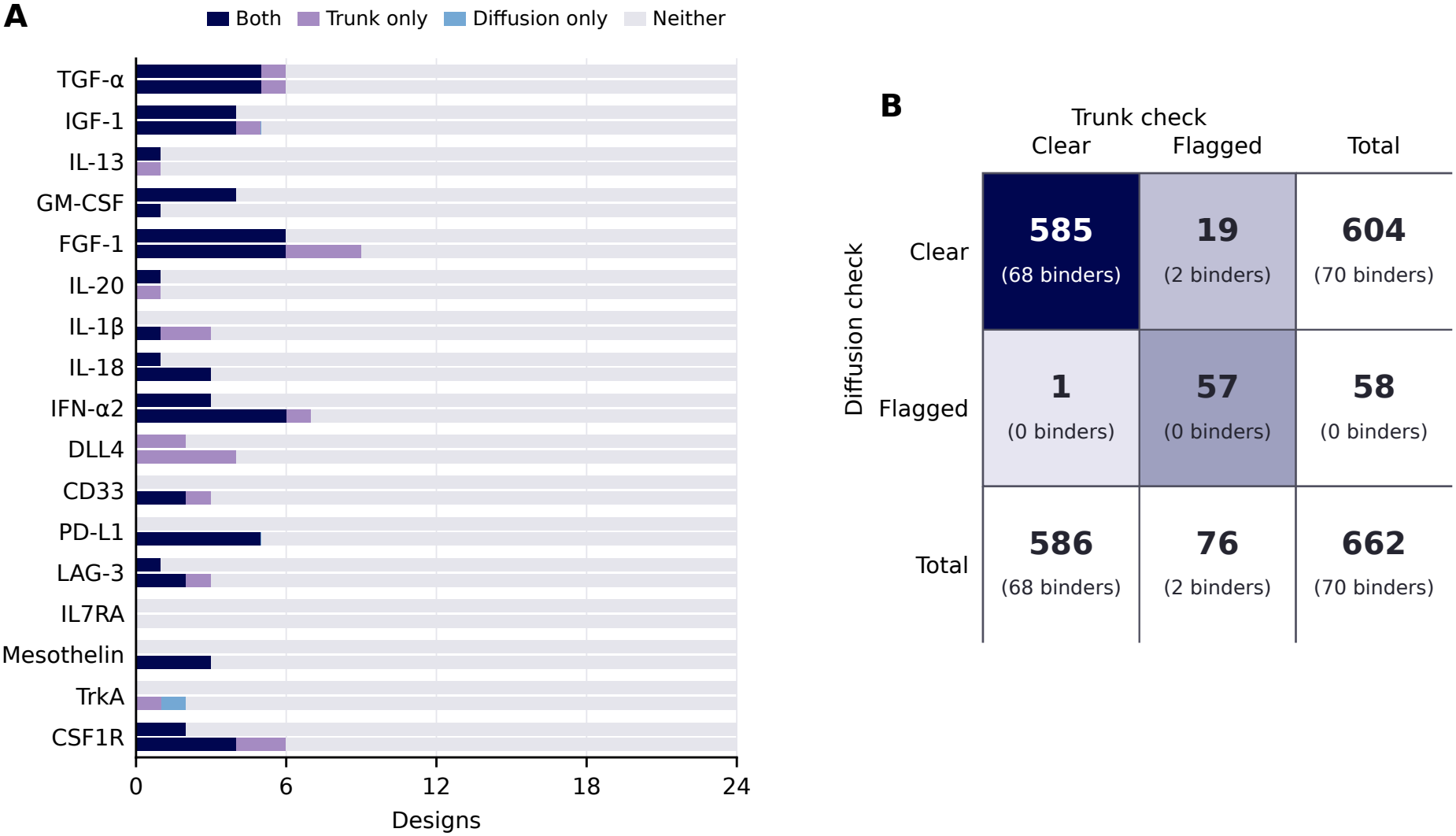
Mirror designs in the tested panels. **(A)** Breakdown by target. For each, the upper bar is Top 24 and the lower bar is Diverse 24. **(B)** Confusion matrix between the two mirror checks.

## Acknowledgements

We thank Nathan Robertson, Pascaline Mary, and Sean Michael for advice and assistance with experimental protocols and Michael Brocidiacono for helpful discussions and feedback.

## Appendix

### A Architecture and training

#### A.1 Architecture

Promera-2 follows AlphaFold 3 in using a recycled Pairformer trunk to condition an all-atom diffusion model [17]. We describe the significant modifications below.

##### Input representations

We embed full protein chains with a frozen 6B-parameter ESM-C encoder [9]. We take a learned mixture of its hidden layers, extract the token embeddings for the model crop, and use the elementwise product and signed difference of the two endpoint embeddings to construct a directed pair feature, following ESMFold2. We add this feature to the initialized pair representation. The architecture also accepts sparse distance and epitope or anti-epitope conditioning.

##### Pairformer and diffusion

We keep 48 Pairformer blocks and widen the pair representation from 128 channels in AlphaFold 3 to 256. Each block applies outgoing and incoming triangular multiplicative updates followed by a SwiGLU transition. We omit triangle attention from the MSA and Pairformer stacks [43, 44] and remove the sequence track and its pair-biased attention from the trunk. The atom diffusion module therefore conditions on the input single representation and the final pair representation. The denoiser uses three-dimensional rotary position embeddings in atom and token attention, where tokens are assigned the centroid of their atoms’ current noisy coordinates at each denoising step.

#### A.2 Training

##### Training data

During training, we sampled experimental biomolecular assemblies from the Protein Data Bank (PDB) with probability 0.35 and predicted protein monomers from the OpenFold3 MGnify distillation set with probability 0.65 [19]. The PDB source used biological assembly 1, a release cutoff of 31 December 2023, a resolution threshold of 4 Å, and at most 300 chains per entry. We followed standard clustering and sampling of PDB entries.

##### Validation

We curated a validation set consisting of 190 antibody–antigen targets extracted from 173 PDB entries first released in 2024, after the training cutoff. Validation used homolog MSAs. We averaged DockQ [45] over the scored antibody–antigen interfaces within each complex, then averaged the per-complex scores over evaluable targets.

##### Loss

Within the distogram loss, we upweighted residue pairs across protein chains by a factor of five.

##### Synthetic interface augmentation

We attempted synthetic interface augmentation on each MGnify example with probability 0.50 throughout training. We drew a boundary within the crop at fraction 0.2+0.6*u*, where *u* ∼ Beta(2, 2), and permuted the non-query MSA rows on one side. This preserved alignment information within each segment and disrupted correspondence between segments. The query row, coordinates, and full-chain ESM-C input remained intact. For the distogram loss, cross-boundary residue pairs received the same fivefold relative weight as pairs across real protein chains.

##### Residue identity augmentation

To expose the model during training to the soft amino acid distributions used at inference, we adopted a masking procedure that replaces one-hot identities with Dirichlet noise. We selected 5% of protein chains and independently selected each residue within those chains with probability 0.30. At selected residues, we replaced the one-hot identity with a soft vector drawn from Dirichlet(**1** + 2.735 **e**_native_) over the 20 standard amino acids. The corresponding atom templates used unknown residue chemistry, ESM-C received its mask token, the query MSA row received X, and the homolog rows received gaps. We recomputed the profile from the modified alignment.

##### Confidence-head training

We trained the PAE heads separately using frozen backbone weights from selected exponential-moving-average checkpoints and experimental PDB examples. Standard confidence training used 3,000 optimizer updates with an effective batch size of 128 examples, crop size of 512, and five sampled structures per example.

##### Training runs

To supply multiple independent checkpoints for design and scoring, we trained three models with the same architecture. The main run reached 60,000 optimizer steps and supplied two design and two scoring checkpoints. The other two runs supplied one scoring checkpoint each at step 40,000.

### B VHH Design

In this section, we describe in greater detail the Promera-2 VHH design algorithm.

#### B.1 Backpropagation-based design and refinement

Design and refinement are built from a single, shared optimization routine (Algorithm 1) and differ only in their initial state, temperature schedule, branching (Algorithms 2 and 3), and a few other step parameters. The optimized state is a matrix of amino-acid probabilities (probs, the default) or logits (logit) over the designable positions D, which are the CDRs of a VHH framework; the framework residues and the weights of all models are held fixed, and cysteine is excluded throughout.

##### Forward pass

At each step the state is sharpened to a soft sequence at the current temperature *T*_*t*_ and passed once through the trunk of one of two design checkpoints, drawn uniformly at random per step. Only the residue-type input carries the soft sequence and its gradient; the ESM-C tokens, the MSA profile and the query row of the (otherwise empty) MSA receive the most probable amino acid at each designed position. During optimization, and never during scoring, dropout with probability 0.5 is applied to the pair features computed from the ESM-C hidden states. All passes use a single trunk iteration under bfloat16 autocast.

##### Design losses

Let B denote the VHH residues, D ⊂ B the designable CDR residues, and T the target residues. We used three objectives during method development, which we describe as follows.

*ESMFold2-derived structural loss*. Our baseline retained the intra-binder contact, target–binder contact, and globularity terms from the ESMFold2 binder-design implementation at their original weights, but omitted the masked ESM-C pseudoperplexity regularizer. The optional epitope loss was inactive in the unguided baseline.^7^

*ipTM and CDR-ipTM losses*. Let *E*_*ijb*_ be the directed trunk PAE logits, with *b* = 0, …, *n*_bin_ − 1, where *n*_bin_ = 64 is the number of bins and the bin centers in angstroms are 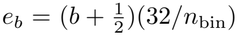. Denoting by *N*_tok_ the number of unpadded tokens in the full input, the expected TM contribution for the pair (*i, j*) is then computed in the usual fashion as

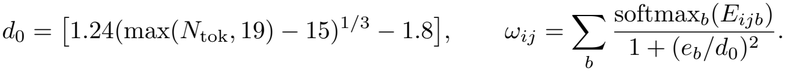

For an arbitrary binder subset X, we may define N_*i*_(X, T) to be T when *i* ∈ X and X when *i* ∈ T, so that we may define the X -specific ipTM score as

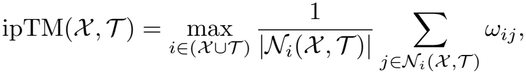

and in turn the respective trunk ipTM and CDR-ipTM objectives via

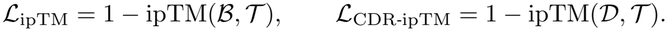

Hotspot-guided design can include an additional epitope term L_epi_ (Appendix B.3).

##### Updates and selection

Under probs, the gradient is masked to the designable positions and allowed amino acids, centered per position, normalized by its global Frobenius norm, and followed by a Euclidean projection of each position back onto the simplex, extending the simplex-projected gradient descent of Ross et al. [22] to the tempered setting (Algorithm 1a). Under logit, a normalized gradient step is taken directly on the logits with a step length proportional to the temperature. The returned sequence is the argmax of the soft sequence at the step with the lowest soft loss, which need not be the last. Every returned sequence is then rescored by four scoring checkpoints (critics).

##### Design

A design run draws one framework from the packaged pool, keeps its native CDR lengths, and starts from nearly uniform probabilities. The temperature follows a cosine from 1.0 to 0.01 over 150 steps, and each run returns one sequence.

##### Refinement

A refinement run starts from an existing binder, which enters as one-hot logits scaled by *β* = 0.8, and follows the prescribed sinusoidal temperature schedule whereby an apex at *T*_max_ = 1.15 is reached at step 40 out of 80, before falling back to *T*_min_ = 0.01 at step 80. At the apex, the trajectory is forked into *N*_br_ = 4 distinct trajectories, or branches, that begin from a shared initial state before diverging stochastically, and in seed-randomized fashion, in accordance with variable choice of design checkpoint and the dropout of language model features.

#### B.2 Population-level refinement

Population-level refinement alternates between selecting a panel of *k* = 128 parents from the current pool and refining them (Algorithm 5). Parents are repeatedly drawn from an approximate Pareto frontier of mean score against a selected task-specific diversity measure (Algorithm 4) and subjected to refinement, with the procedure repeated until the initial prescribed compute budget is met.

##### Filtering criteria

At the end of each refinement round, new designs are filtered to remove those with a predicted mirror-image binding mode (Appendix B.4), and those with low trunk-derived epitope consensus. For the latter criterion, per-critic epitopes are constructed as the set of target surface residues (relative solvent accessibility ≥ 0.25 in a target-only reference structure) with highest distogram-derived contact probability (at most 12 Å) at least 0.7. We further require a non-empty consensus footprint among the four critics (defined as those residues present in at least 3/4 critics), and a mean pairwise Jaccard index of at least 0.7.

##### Vendi score

For a panel S of *k* designs and a similarity kernel *κ* with unit diagonal, let *λ*_1_, …, *λ*_*k*_ be the eigenvalues of **K**_*S*_ */k*, with 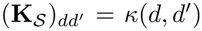. The Vendi score [32] is V_1_(S) = exp(−∑_*i*_ *λ*_*i*_ log *λ*_*i*_), the effective number of distinct designs in S, ranging from 1 (all identical) to *k* (all mutually dissimilar).

##### Similarity kernels

We use three notions of similarity between designs, each computed from the four critics’ outputs.

- *Epitope overlap* (default). We use the modified Jaccard kernel 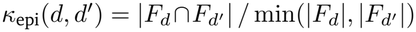. To avoid score inflation for nested epitopes, we replace the denominator in the standard Jaccard index 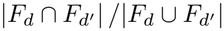 with 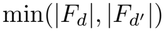.
- *Pose*. Each design is represented by its set of contact pairs (target residue, IMGT position of the binder residue [46]), retained when the pair has contact probability at least 0.7 under at least three critics, with binder positions numbered by ANARCII [47]. *κ*_pose_ is then the Jaccard index of two such sets. Two designs on the same epitope in different orientations, or contacting it with different loops, are thereby distinguished.
- *CDR sequence. κ*_CDR_(*d, d*^*′*^) = 1−*δ*(*d, d*^*′*^), where *δ*(*d, d*^*′*^) is the sum of the per-CDR Levenshtein distances divided by the sum of the per-CDR longer lengths.

###### Algorithm 1

**VHH-Optimize**. Shared optimizer of design and refinement.

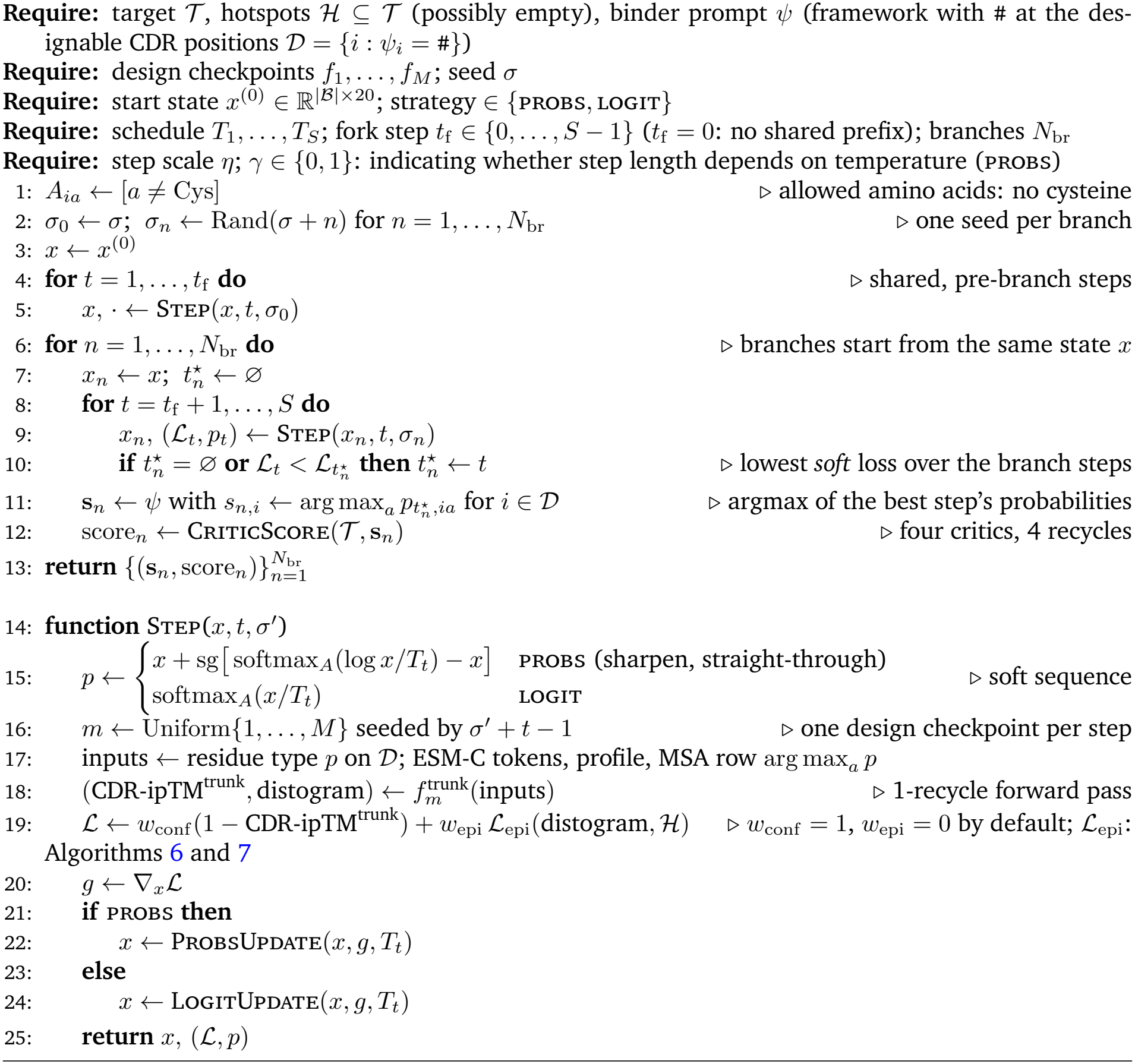

Although not a kernel-derived diversity measure, the *surface coverage* exp(*H*(*q*))*/N*_surf_ of a panel of designs, where *q*_*i*_ is the fraction of all footprint memberships in S that fall on the residue *i* and *N*_surf_ is the number of target surface residues, yields a complementary notion of diversity which sits in the interval [0, 1], and which can be used, for example, to compare panel breadth across targets.

##### Modifications for indefinite kernels

The Vendi score is defined for positive semidefinite (PSD) kernels, for which the *λ*_*i*_ are nonnegative, sum to one, and thus form a probability distribution. For non-PSD kernels, including *κ*_epi_, we symmetrize by discarding all negative eigenvalues before computing the Vendi score.

##### Pareto frontier construction

The *k*-set of highest mean score subject to V_1_(S) ≥ *τ* is approximated by local search in Algorithm 4. Prior to search, the design pool is de-duplicated by greedily clustering within CDR distance *δ*_max_ = 0.4 in descending order of score. Each rung of the frontier is then approximated greedily by two series of swaps starting from either an initial warm-start set, or else the top-scoring clusters: the first series maximizes the ratio of diversity added to score given up, thereby realizing the desired diversity threshold, after which additional swaps are opportunistically made to increase mean score while remaining above the prescribed diversity threshold.

###### Algorithm 1a

**State updates**. Probability and logit steps of Algorithm 1.

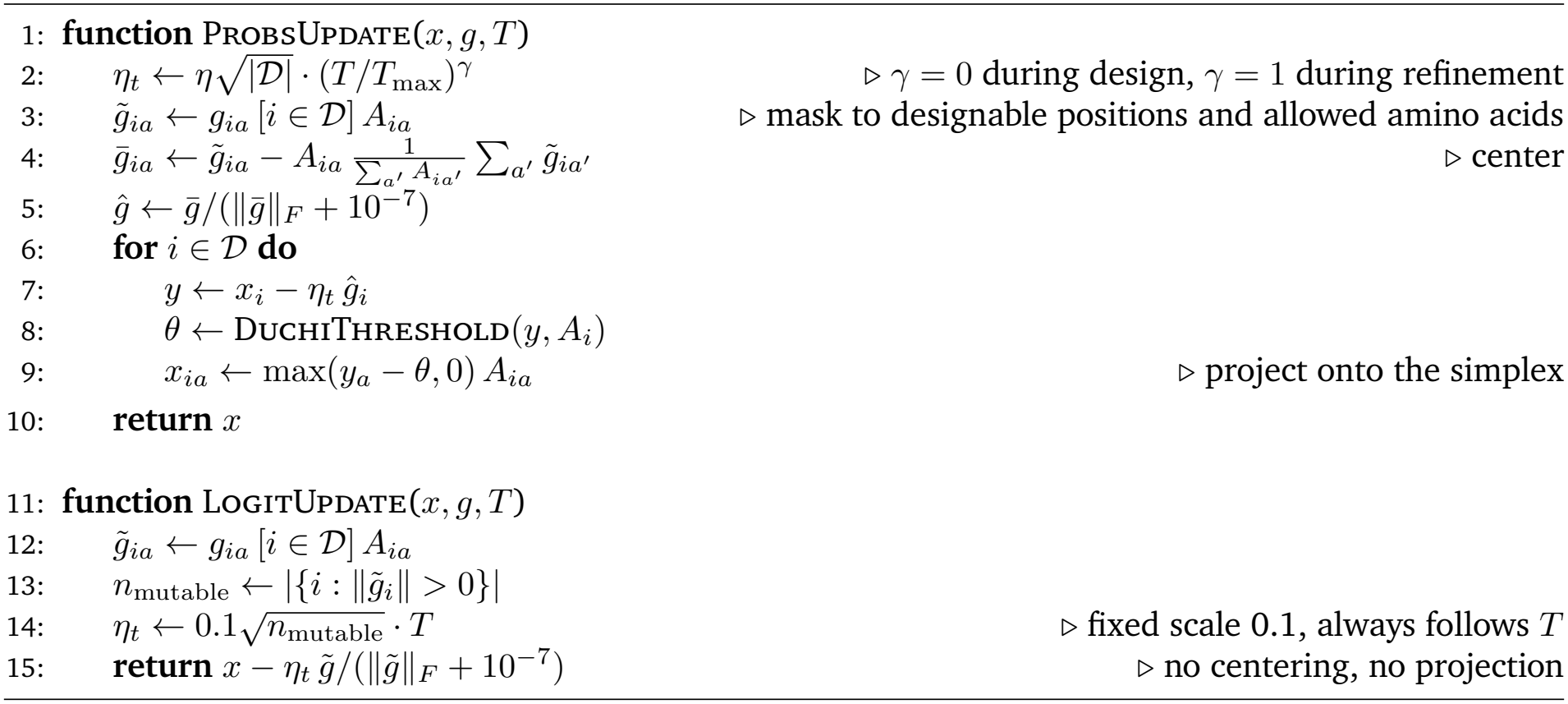

###### Algorithm 2

**VHH-Design**. Wrapper over Algorithm 1.

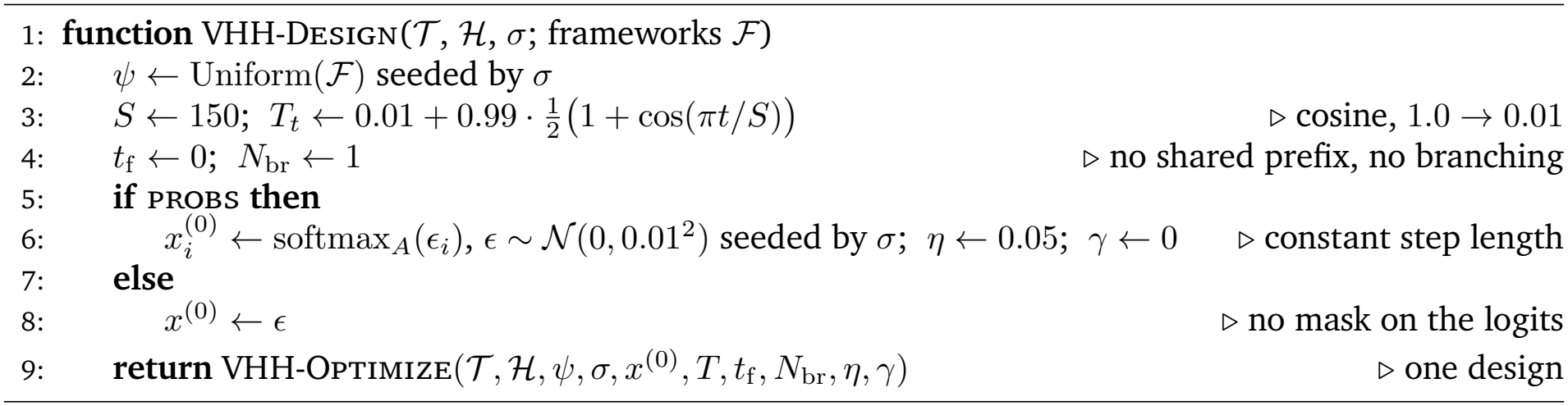

###### Algorithm 3

**VHH-Refine**. Wrapper over Algorithm 1.

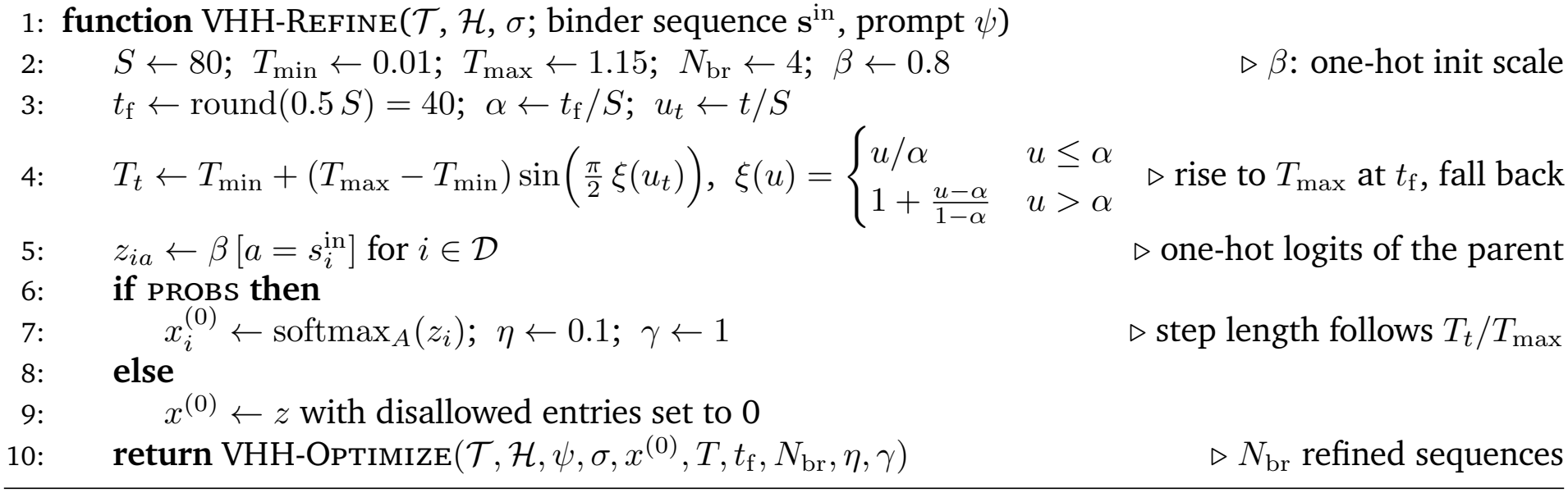

###### Algorithm 4

**Approximate Pareto Frontier**. Score–diversity frontier over *k*-sets.

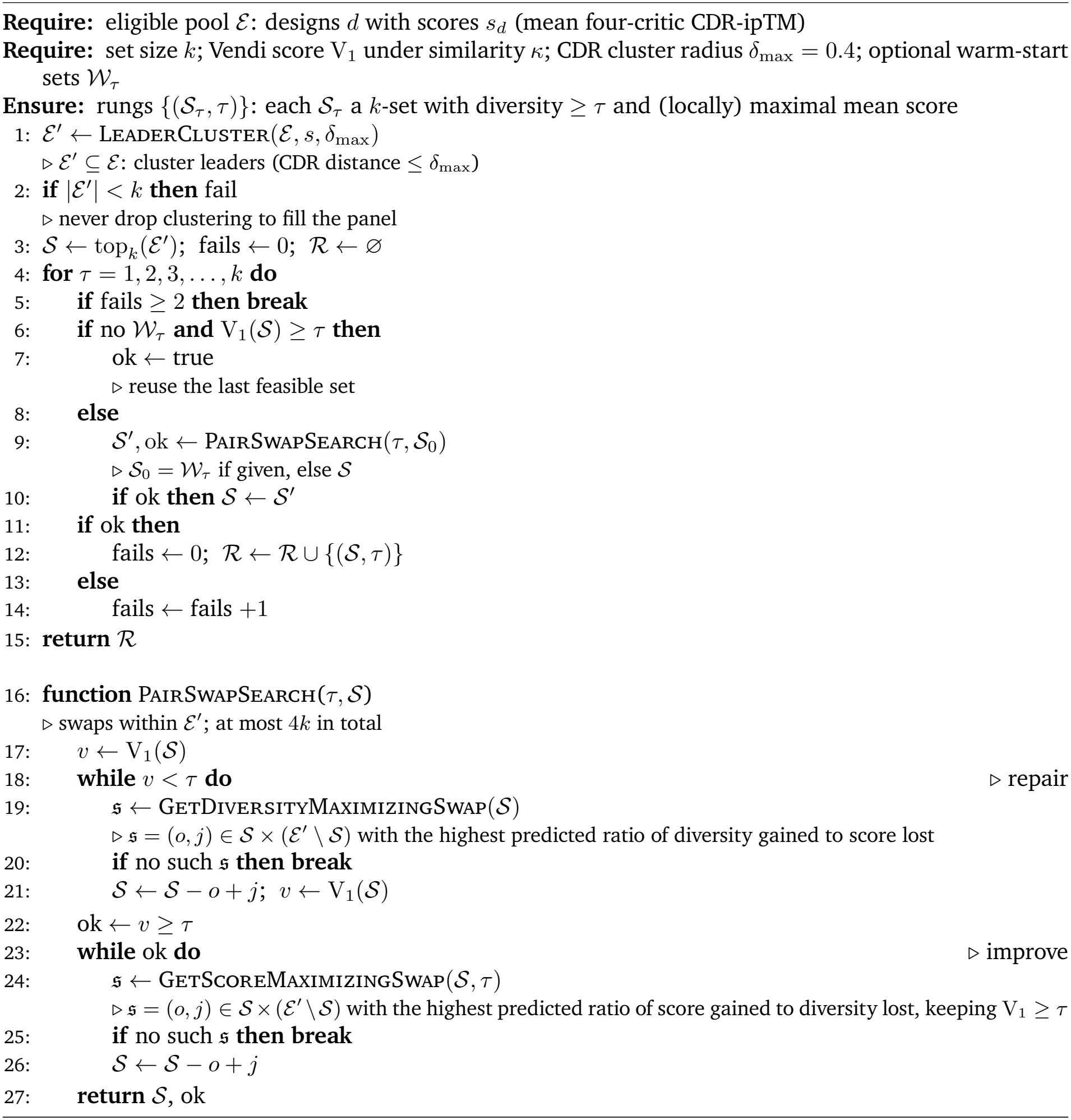

##### Choice of rung and budget

We consider two rules for choosing the parents from the frontier. The *top rung* is the unconstrained top-*k* (*τ* = 1), while the *diverse rung* is the most diverse set whose mean score is at least max(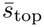 − 0.05, 0.85), with 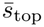 the mean score of the top rung.

###### Algorithm 5

**Design with Population Refinement**. Budgeted design and refinement campaign.

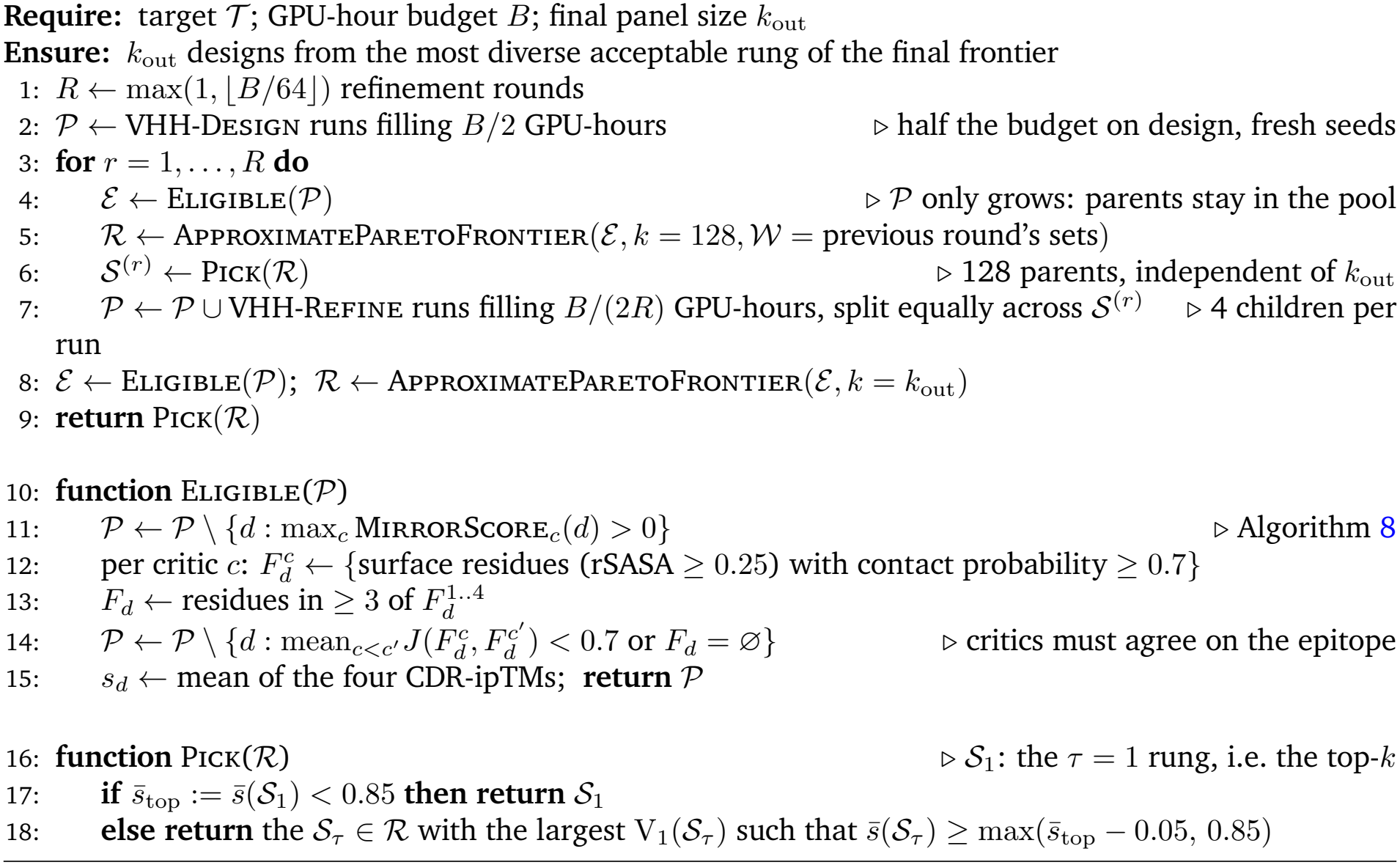

#### B.2 Epitope conditioning

All campaigns reported in the main text were unguided, with the exception of the apelin receptor campaign, which used a contact loss (Appendix D). However, Promera-2 supports several hotspot objectives, which we describe below.

##### Hotspot-restricted ipTM (default)

Denoting by H the selected hotspot residues, the CDR-ipTM objective 1 − ipTM(D, T) (defined above) is replaced by 1 − ipTM(D, H), in doing so limiting the ipTM computation to CDR-hotspot and hotspot-CDR residue pairs. No term is added to the loss (*w*_epi_ = 0 in Algorithm 1).

##### Contact losses

Alternatively, the CDR-ipTM is kept intact and an auxiliary, distogram-derived contact loss term is added as an aggregation of either binary contact probabilities (Algorithm 6) [9], or as a truncated cross-entropy term (Algorithm 7) [10].

##### Epitope scanning

To optionally further promote geometric diversity during the design stage, epitope scanning repeatedly draws seed-randomized anchoring residues across the target surface and constructs epitopes as nearby surface residues whose C*α* atoms sit within a fixed threshold distance (by default 10 Åof that of the anchor. The resulting hotspot set is passed to the design routine making use of one of the aforementioned hotspot conditioning mechanisms.

###### Algorithm 6

**Contact-NLL**. Binary epitope contact loss (L_epi_ of Algorithm 1, mode `contact_nll`).

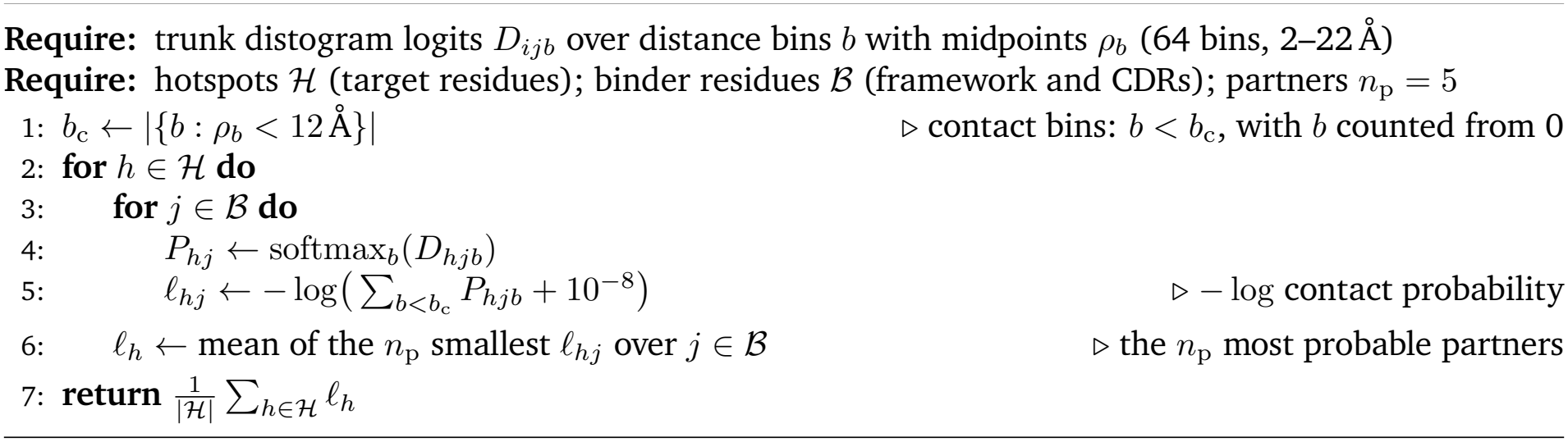

###### Algorithm 7

**Contact-CE**. Categorical epitope contact loss (L_epi_ of Algorithm 1, `mode contact_ce`).

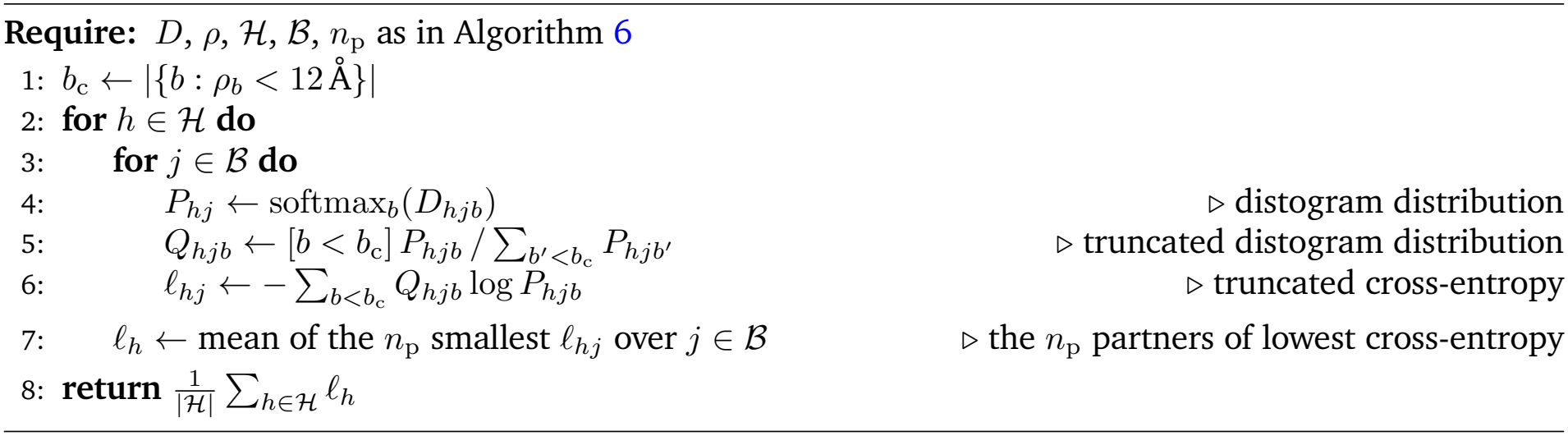

#### B.4 Mirror designs

We observed that Promera-2 occasionally generates sequences that yield very high ipTM but appear to correspond to inversions of the interface. Samples drawn for such sequences may show a mirror-image VHH or target chain (Figure 7), although the amino acids remain of the correct chirality. However, the inversion is not always consistent across samples or critics. Hence, we employ two rules for filtering mirror designs:

- **Trunk filter**. The filter uses each critic’s trunk contact predictions to compare the best rotation with the best reflected alignment on both sides of the interface (Algorithm 8). A positive score means that reflection gives a lower RMSD on average. We reject the design if any critic gives a positive score or predicts contacts involving fewer than four residues on either side.
- **Diffusion filter**. Each of four scoring checkpoints generates five structures per design. We flag a design if any sample gives a lower C*α* RMSD to the parent VHH framework under reflection than under proper rotation, or shows backbone-*ϕ* inversion in the VHH or target. The angle test counts non-glycine residues with defined *ϕ* and requires at least 20 per chain. It flags a chain if more than 20% of the counted residues across the entire chain have positive *ϕ*.

##### Algorithm 8

**Mirror Score**. Trunk heuristic for mirror-image binding modes.

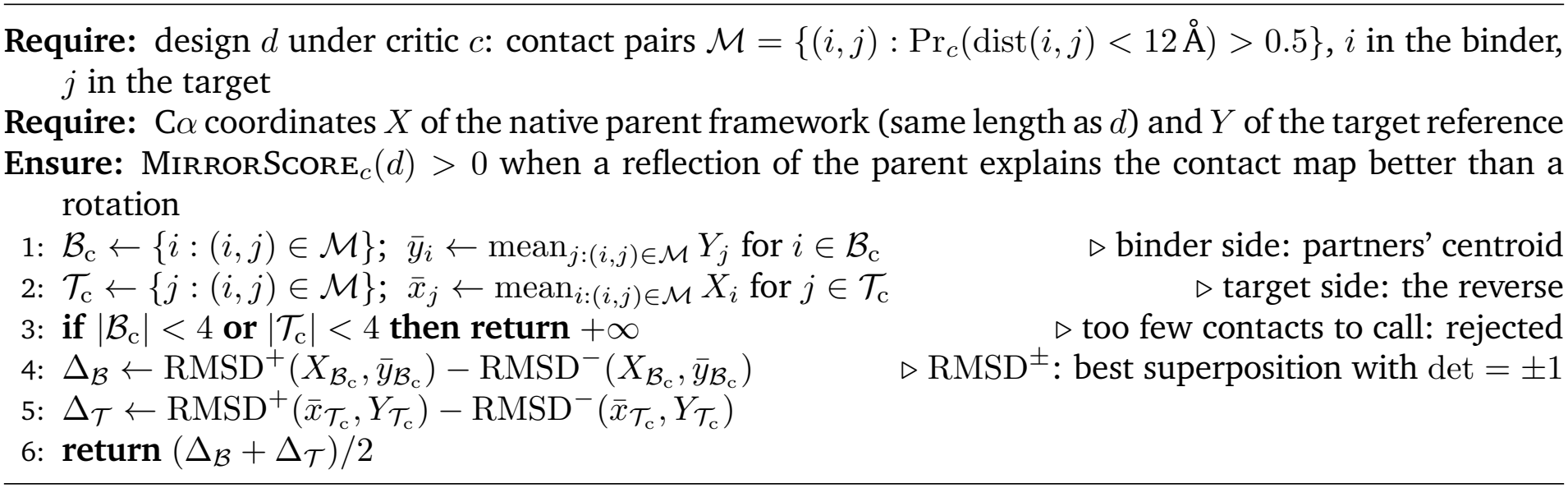

### C Additional design campaign results

#### C.1 Selection frontiers

#### C.2 Sequence and geometry statistics

#### C.3 SPR sensorgrams

#### C.4 Epitograms and predicted poses

#### C.5 Analysis of mirror designs

We audited the 662 unique tested designs using both filters described in Appendix B.4. The two filters agreed on 642 designs (97.0%), with 77 designs (11.6%) flagged by at least one filter. The trunk filter flagged more designs, including two binders. None of the designs flagged by the diffusion filter bound.

### D APJ design campaign for GPCR agonism

#### Design

We targeted full-length human APJ (380 residues) with the design and refinement protocol in Appendix B.1. Each initial run drew from 16 nanobody frameworks from Thera-SAbDab [48], and utilized the binary contact loss (Algorithm 6) with weight *w* = 0.5 targeting the 38 APJ residues within 4.5 Å of JN241-9 in PDB 9LR1 as hotspots (Appendix B.3, Figure 5A). The initial round used 22 GPU-hours. We refined 48 designs that passed the pose screen using the CDR-ipTM objective, generating 968 variants in 32 GPU-hours.

The Promera-2 training set included structures released through 31 December 2023. Of the nine PDB entries of APJ bound to JN241 or JN241-9, only the earliest, APJ bound to the antagonist JN241 (PDB 6KNM [39]), was in the training set. No CDR of an ordered design shared a stretch of six consecutive residues with either nanobody.

#### Selection

We co-folded each candidate with APJ using ESMFold2 [9] (five seeds) and Boltz-2 [49] (three seeds). We required mean pairwise DockQ of at least 0.4 within each model and at least 0.3 between models. Of the 228 initial designs, 79 met those thresholds. We discarded five of those 79 and 16 refined variants because the four critics disagreed on which receptor surface they contacted. For refined variants, we also required that the ESMFold2 poses placed the deepest CDR3 atom at least 9.5 Å below the plane through the extracellular ends of the seven transmembrane helices and contacted at least four of six pocket-floor residues (Y35, I109, F110, Y264, T295, and Y299). This depth threshold separates the predicted poses of JN241-9 and JN241.

Of the 520 refined variants that passed all filters, we selected 85 by mean CDR-ipTM. We took 40 whose deepest CDR3 residue in the highest-ipTM ESMFold2 pose was aromatic, then 45 from the remaining variants. We took at most one variant per refinement run and two per starting design. We also selected four initial designs with an aromatic tip, two of which fell below the depth threshold.

#### Expression and purification

VHH designs were expressed by cell-free protein synthesis (GenScript CFXpress PLUS E. coli CFPS kit, cat. RP-D00006-1) from 125 ng of linear DNA template (Twist Bioscience) carrying a T7 promoter, ribosome-binding site, VHH coding sequence, Twin-Strep tag, and T7 terminator. Reactions were purified on Strep-Tactin XT magnetic beads (IBA Lifesciences) with a KingFisher instrument (Thermo Fisher Scientific). We used the purified eluates for the screen and both dilution series. Protein concentrations were measured on a Qubit Flex fluorometer. The reference agonist, [Pyr^1^]-apelin-13, was purchased from R&D Systems (catalog no. 2420).

#### cAMP assay

We measured APJ activation using the cAMP Hunter eXpress GPCR assay for APJ in CHO-K1 cells (Eurofins DiscoverX, AGTRL1, catalog no. 95-0147E2CP2M) according to the manufacturer’s instructions. Briefly, we plated APJ-overexpressing CHO cells overnight at 37 ^*°*^C, replaced the medium with assay buffer containing 15 *µ*M forskolin and test article, and incubated for 30 min at 37 ^*°*^C. We then followed the kit instructions for cAMP detection and measured luminescence on a Varioskan LUX microplate reader (Thermo Scientific), with a read time of 1 s per well.

### E In silico results

#### E.1 In silico design benchmark

We compare the design pools and selected panels of seven VHH design methods in silico, following the BenchBench-NanobodyDesign benchmark. Full details on target selection, framework selection, method orchestration, panel assembly and scoring can be found in the benchmark manuscript [18]. Here, we report in silico results for all 20 targets in the computational benchmark.

##### Methods

We compared the six methods in the original benchmark (BindCraft2, BoltzGen, ESMFold2, Germinal, mBER and Promera-2) with OpenDDE-v2 [12]. We ran OpenDDE-v2 under the same constraints: the same GPU budget, no hotspot selection, and fixed frameworks and CDR lengths. OpenDDE-v2 redesigned all three CDRs at the framework’s lengths, sampling backbones with 10 trunk passes, 200 diffusion steps and 5 samples per seed. ProteinMPNN (soluble model) decoded one sequence per backbone, and OpenDDE-v2 refolded each design with the benchmark’s target MSA and no templates. We kept the designs with binder ipTM ≥ 0.60, scDockQ ≥ 0.23 and buried surface area ≥ 400 Å^2^, the thresholds defined in the OpenDDE-v2 manuscript, and did not apply its epitope-contact or developability criteria. Binder ipTM is the ipTM between the target and VHH chains of the refold, and scDockQ is the DockQ of the refold against the generated backbone. For each target, we removed duplicate sequences from the passing designs and selected the 24 with the highest binder ipTM.

##### Scoring with Mol-1

We scored all selected panels with Mol-1 [11] as an in silico oracle. We chose Mol-1 because its ipTM has been shown to correlate strongly with experimental success rate [18], and because none of the design protocols in this comparison used Mol-1. We co-folded every selected design with its target, using one seed, 5 samples, 20 trunk passes and 200 diffusion steps. We supplied the target MSA and the binder sequence without templates. The Mol-1 ipTM of a design is the mean over its samples.

##### Pools and panels

Table 2 summarizes the selected panels of each method over the 20 targets. Figure 13 shows pool size and panel CDR diversity for each target, and Figure 14 the Mol-1 ipTM of every selected design. The distance between two designs is the Levenshtein distance over their three CDRs, normalized and weighted by CDR length. We clustered each panel with a greedy leader algorithm: we took the designs in order and assigned each to the first cluster whose leader was within a distance of 0.4, or started a new cluster with that design as its leader. We define the epitope of a design as the set of target residues within 5 Å of the VHH in at least 3 of its 5 Mol-1 samples. We computed the similarity of two epitopes using the Jaccard similarity of their footprints, and computed the epitope Vendi score of a panel using this score. We also counted the target residues in the union of a panel’s epitopes.

**Table 1.** Training phases.

| Steps | Crop tokens | Effective batch | Diffusion multiplicity | Trunk passes |
|---|---|---|---|---|
| 0–35,000 | 384 | 256 | 48 | 4 |
| 35,000–45,000 | 512 | 256 | 48 | 4 |
| 45,000–50,000 | 640 | 256 | 32 | 4 |
| 50,000–60,000 | 512 | 256 | 48 | 10 |

**Table 2.** Selected design panels. For CDR diversity, we report the number of CDR clusters among the 24 designs selected per target, the mean pairwise CDR distance, and the Vendi score. Each value is the median across targets. Panel epitope diversity is the Vendi score of the Mol-1 epitopes of the selected designs and the number of target residues they cover together, each as the median over targets. Panel Mol-1 ipTM is the median over all selected designs and the percentage of them at 0.8 or above. Bold marks the highest value in a panel column and italics the second highest; tied values share a mark.

|  | **Panel CDR diversity** |  |  | **Panel epitope diversity** |  | **Panel Mol-1 ipTM** |  |
| **Method** | **Clusters** | **Distance** | **Vendi** | **Vendi** | **Residues** | **Median** | **≥ 0.8 (%)** |
|---|---|---|---|---|---|---|---|
| BindCraft2 | **24** | *0.81* | *18.4* | 3.2 | 65.5 | 0.870 | 75 |
| BoltzGen | 12 | 0.55 | 8.7 | **5.1** | 89.5 | 0.321 | 9 |
| ESMFold2 | **24** | 0.80 | 18.0 | 4.3 | *104* | 0.904 | 70 |
| Germinal | 12.5 | 0.79 | 11.7 | 3.2 | 75 | 0.737 | 41 |
| mBER | 6.5 | 0.59 | 5.6 | 4.3 | 85.5 | 0.426 | 31 |
| OpenDDE-v2 | 14.5 | 0.61 | 10.0 | 2.9 | 59.5 | *0.917* | *76* |
| Promera-2 | **24** | **0.85** | **19.0** | *4.6* | **105.5** | **0.931** | **86** |

**Figure 13.**
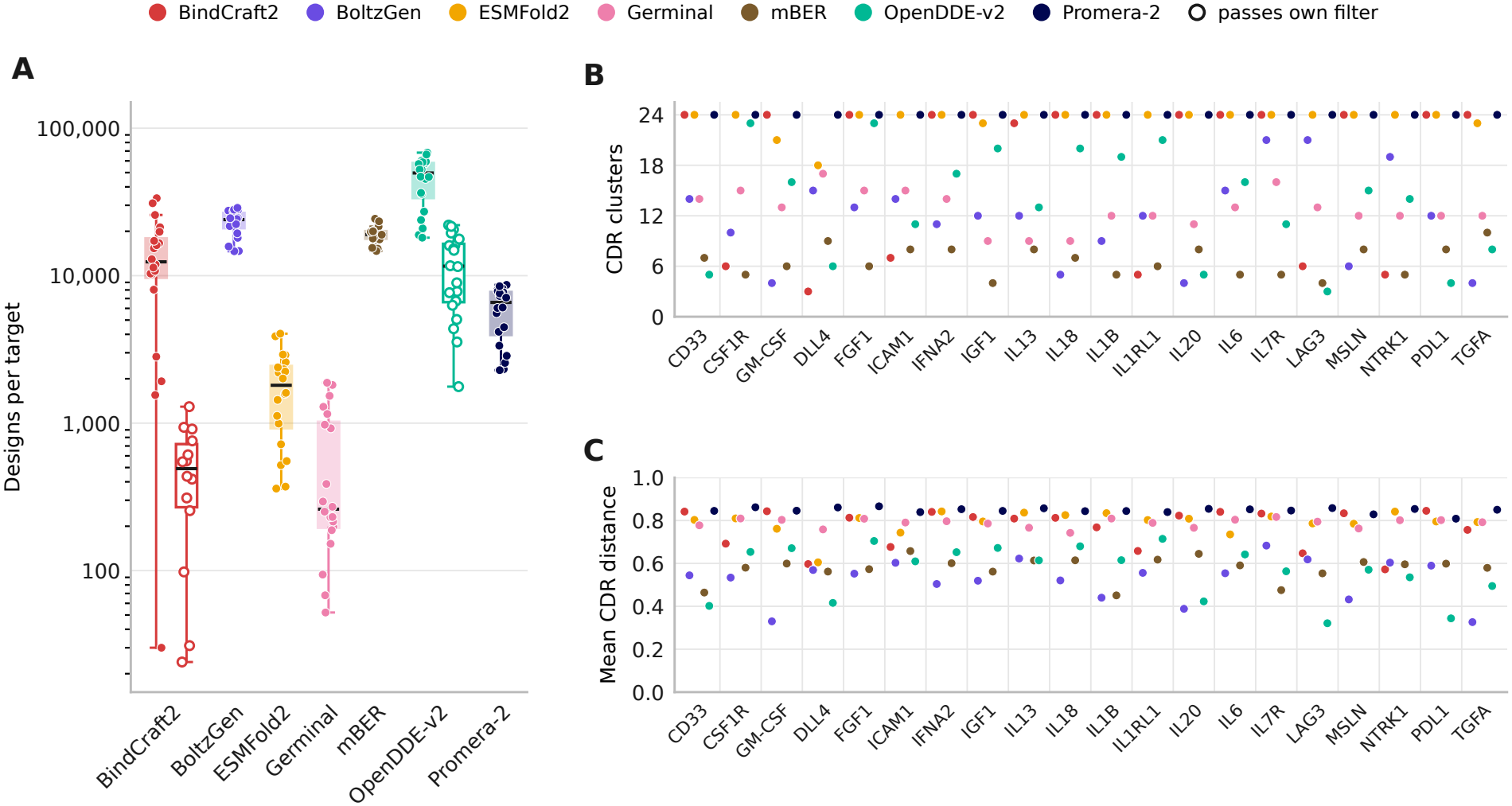
Design pools and panel CDR diversity by target. **(A)** Designs per target for each method, one point per target (log scale). Filled boxes show the pool and open boxes the designs that pass the method’s own filter. Boxes span the quartiles with a line at the median. **(B)** CDR clusters among the 24 selected designs of each target, one point per method. **(C)** Mean pairwise CDR distance of the selected designs of each target.

**Figure 14.**
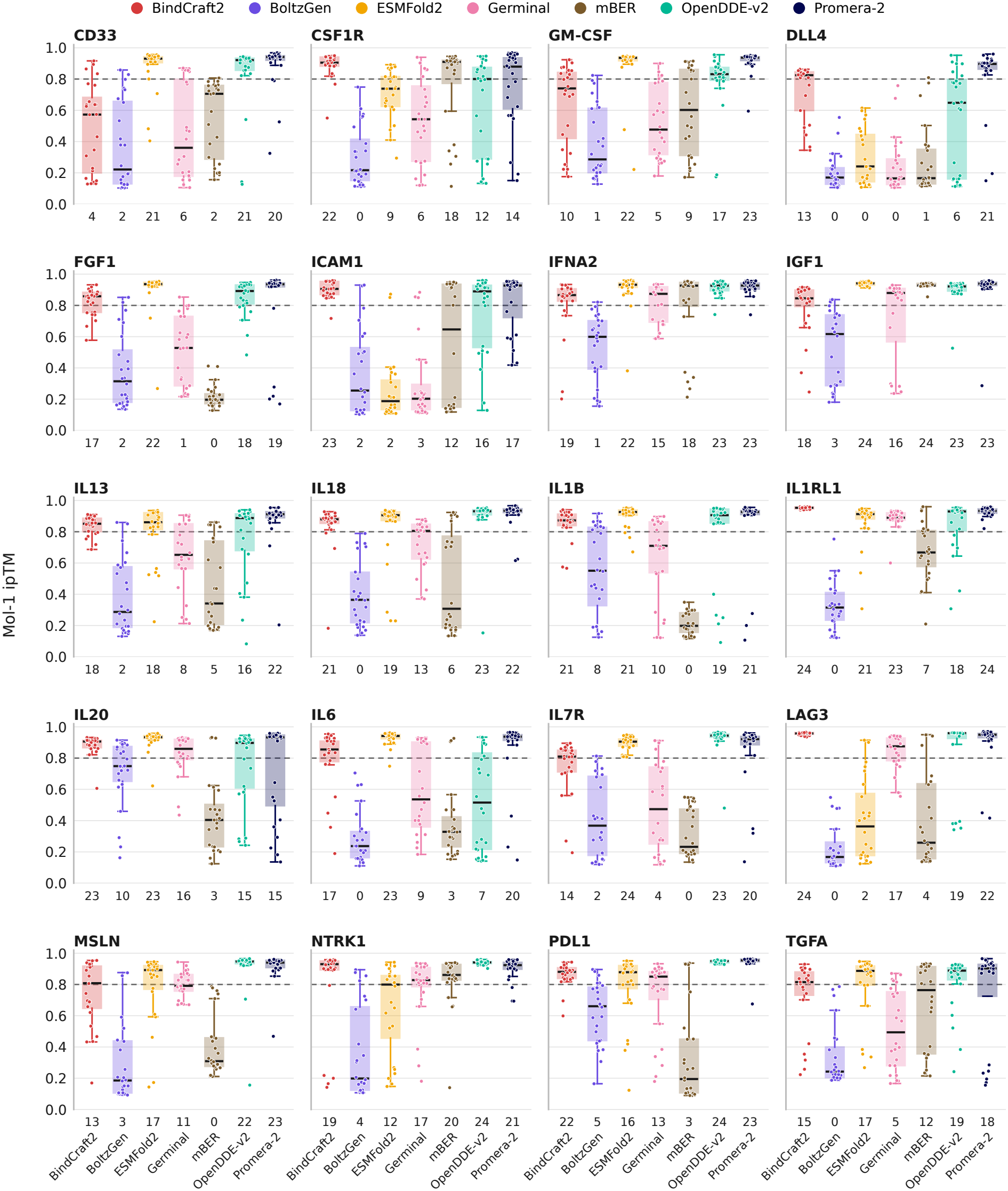
Mol-1 ipTM of the selected designs by target. One point per selected design. Boxes span the quartiles with a line at the median and the number under each box counts the designs with Mol-1 ipTM of 0.8 or higher.

#### E.2 Binder filtering benchmark

We compare Promera-2 with four open-source co-folding models on how well their confidence metrics separate binders from nonbinders. We benchmarked filtering performance on three datasets.

##### Models and settings

We compare Promera-2 with Boltz-2 [49], ESMFold2 [9] with its ESMFold2.1 checkpoint, Mol-1 [11] and OpenDDE-v2 [12]. We ran all five models under matched settings: 5 seeds, 10 trunk passes, the same unpaired MSA for each target chain, and no MSA for designed binders. For each applicable model, we drew 5 samples per seed with 200 diffusion steps, yielding 25 predictions per pair. As Promera-2 scores using the confidence head directly from the trunk, we draw no diffusion samples from Promera-2. We score each pair with an ensemble of four Promera-2 checkpoints. These matched settings differ from some models’ release defaults, but were selected to provide parity.

##### Input preparation

We built one MSA for every target chain with an MMseqs2 search of the ColabFold databases (UniRef30 and the ColabFold environmental database), and gave every model the same MSA. We did not pair the MSAs of different chains.

### Datasets

*Overath et al*. This meta-analysis [50] collects de novo binders from published design campaigns together with their experimental outcomes. It contains 3,669 designed binders of 13 to 250 residues (median 65) against 15 targets, including 394 binders.

*SAbDab 2025*. Our final set comprised 51 nanobody–antigen complexes from SAbDab [51] with structures from 2025, each with a single-chain antigen. We kept the earliest-released structure of each nanobody and one nanobody per antigen accession, and removed two complexes (9KQC, 9NTQ) with non-standard nanobody sequences, leaving 51. We paired every antigen with every nanobody, yielding 2,601 candidate pairs, where each antigen has one true binder and 50 putative nonbinders. Antigens have 60 to 863 residues (median 321) and nanobodies 116 to 240 (median 131).

*AABio*. We report results on an unpublished AlphaSeq screen [52] provided by A-Alpha Bio of designed minibinders against target VHHs, shared with us privately under a license that permits us to report benchmark results. To reproduce this analysis, users must obtain their own license for this data from A-Alpha Bio. The screen contains 25,518 pairs. A candidate pair is called a binder when its AlphaSeq affinity for the intended target is 10 µM or tighter. Weaker, ambiguous, and unmeasured pairs count as nonbinders.

### Results

Tables 3 to 5 report average precision (AP) and the enrichment factor at 10% for each model and score across the three datasets. To compute AP for a target, we rank its candidates by score and average the precision at the rank of each binder. The enrichment factor at 10% is the fraction of binders among a target’s top-scoring 10% of candidates, divided by the fraction of binders among all its candidates. We compute both metrics within each target and then average over targets. Figure 15 shows the fraction of a target’s binders among its best-scoring candidates against the fraction of candidates kept, averaged over targets, for the local interaction score (LIS) [53] at five seeds.

**Table 3.** Binder filtering on Overath et al. AP and enrichment factor at 10% within each target, averaged over the 15 targets, for ipTM, ipSAE [54] and the local interaction score (LIS) [53], at five seeds and at one seed (mean ± s.d. over the five seeds). Bold marks the best method and italics the second best.

|  | **5 seeds** |  |  |  |  |  | **1 seed** |  |  |
|  | **AP** |  |  | **Enrichment @ 10%** |  |  | **AP** |  |  |
| **Model** | **ipTM** | **ipSAE** | **LIS** | **ipTM** | **ipSAE** | **LIS** | **ipTM** | **ipSAE** | **LIS** |
|---|---|---|---|---|---|---|---|---|---|
| Boltz-2 | 0.319 | 0.361 | 0.307 | 2.19 | 3.05 | 2.18 | 0.327 ± 0.014 | 0.368 ± 0.019 | 0.308 ± 0.003 |
| ESMFold2 | **0.475** | **0.547** | *0.509* | 3.70 | *5.21* | **4.29** | *0.469* ± 0.011 | **0.532** ± 0.017 | *0.492* ± 0.013 |
| Mol-1 | 0.467 | 0.504 | 0.476 | *3.88* | 4.45 | 4.18 | 0.454 ± 0.012 | 0.490 ± 0.016 | 0.457 ± 0.018 |
| OpenDDE-v2 | 0.361 | 0.411 | 0.405 | 3.27 | 3.88 | 3.97 | 0.355 ± 0.003 | 0.412 ± 0.009 | 0.400 ± 0.008 |
| Promera-2 | *0.473* | *0.531* | **0.512** | **3.92** | **5.22** | *4.22* | **0.470** ± 0.005 | *0.524* ± 0.010 | **0.507** ± 0.014 |
| Random | 0.176 |  |  | 1.00 |  |  | 0.176 |  |  |

**Table 4.** Binder filtering on SAbDab 2025. AP and enrichment factor at 10% within each target, averaged over the 51 targets, with columns and marks as in Table 3.

|  | **5 seeds** |  |  |  |  |  | **1 seed** |  |  |
|  | **AP** |  |  | **Enrichment @ 10%** |  |  | **AP** |  |  |
| **Model** | **ipTM** | **ipSAE** | **LIS** | **ipTM** | **ipSAE** | **LIS** | **ipTM** | **ipSAE** | **LIS** |
|---|---|---|---|---|---|---|---|---|---|
| Boltz-2 | 0.338 | 0.345 | 0.330 | 3.33 | 3.75 | 3.39 | 0.339 ± 0.014 | 0.342 ± 0.013 | 0.335 ± 0.011 |
| ESMFold2 | 0.486 | 0.519 | 0.480 | 6.10 | *6.51* | 6.29 | 0.451 ± 0.030 | 0.444 ± 0.032 | 0.451 ± 0.028 |
| Mol-1 | *0.535* | *0.573* | *0.602* | *6.12* | 6.49 | *6.49* | *0.519* ± 0.037 | *0.517* ± 0.036 | *0.524* ± 0.034 |
| OpenDDE-v2 | **0.618** | **0.620** | **0.617** | **7.08** | **7.27** | **7.08** | **0.627** ± 0.022 | **0.621** ± 0.028 | **0.619** ± 0.027 |
| Promera-2 | 0.498 | 0.513 | 0.515 | 5.92 | 6.29 | 6.08 | 0.487 ± 0.014 | 0.507 ± 0.011 | 0.521 ± 0.017 |
| Random | 0.089 |  |  | 1.00 |  |  | 0.089 |  |  |

**Table 5.** Binder filtering on AABio. AP and enrichment factor at 10% within each target, averaged over targets, with columns and marks as in Table 3.

|  | **5 seeds** |  |  |  |  |  | **1 seed** |  |  |
|  | **AP** |  |  | **Enrichment @ 10%** |  |  | **AP** |  |  |
| **Model** | **ipTM** | **ipSAE** | **LIS** | **ipTM** | **ipSAE** | **LIS** | **ipTM** | **ipSAE** | **LIS** |
|---|---|---|---|---|---|---|---|---|---|
| Boltz-2 | 0.139 | 0.142 | 0.111 | 1.92 | 1.93 | 1.62 | 0.139 ± 0.001 | 0.140 ± 0.003 | 0.110 ± 0.001 |
| ESMFold2 | 0.164 | 0.170 | 0.158 | 2.31 | 2.53 | 2.31 | 0.168 ± 0.007 | 0.173 ± 0.008 | 0.154 ± 0.004 |
| Mol-1 | *0.183* | 0.182 | 0.161 | 2.36 | 2.34 | 2.31 | 0.173 ± 0.003 | 0.172 ± 0.001 | 0.152 ± 0.004 |
| OpenDDE-v2 | **0.208** | **0.209** | **0.188** | **2.58** | **2.68** | **2.65** | **0.204** ± 0.002 | **0.204** ± 0.004 | **0.184** ± 0.005 |
| Promera-2 | 0.181 | *0.188* | *0.168* | *2.53* | *2.67* | *2.32* | *0.182* ± 0.003 | *0.186* ± 0.003 | *0.166* ± 0.002 |
| Random | 0.085 |  |  | 1.00 |  |  | 0.085 |  |  |

**Figure 15.**
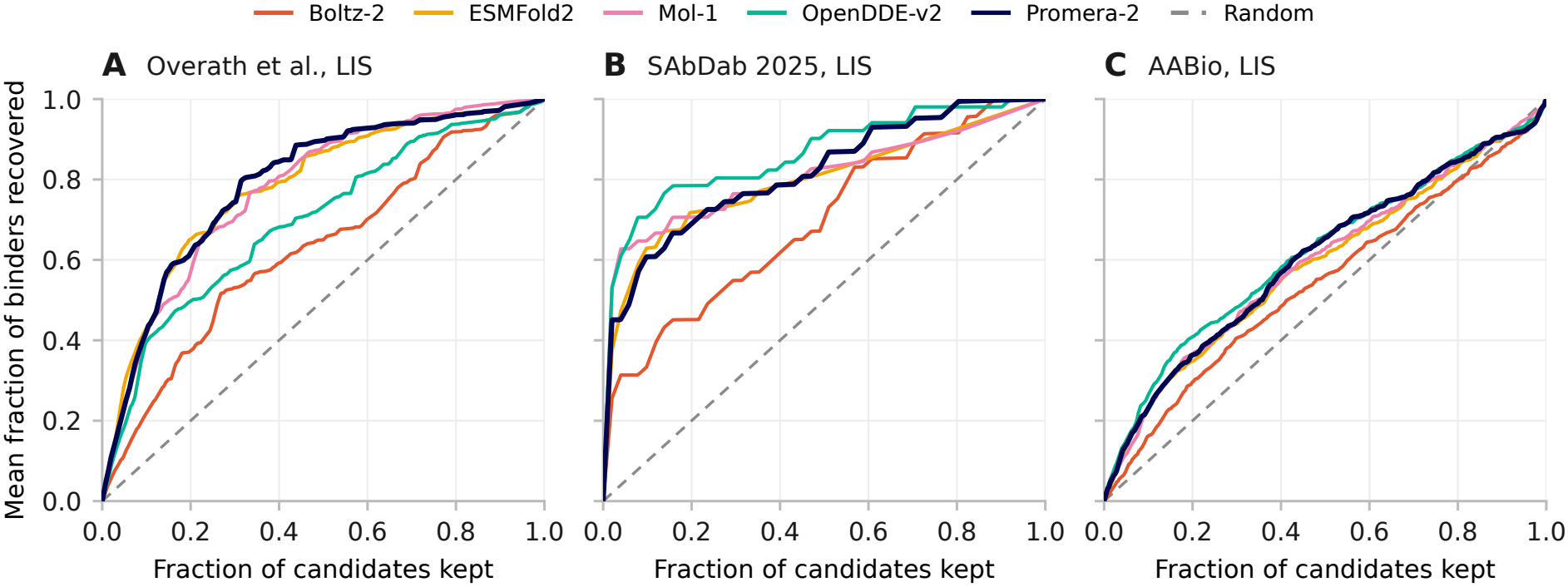
Binder recovery for LIS at five seeds. Fraction of a target’s binders among its best-scoring candidates against the fraction of candidates kept, averaged over targets, on **(A)** Overath et al., **(B)** SAbDab 2025 and **(C)** AABio.

## Footnotes

1 A fourth entry point, gathered atom embeddings, was removed following [21].

2 1433B, AMBP, CSF1, EFNA1, PDL2, RNF43, SORCN, XIAP.

3 We opt to use the non-positive-semidefinite, Jaccard-esque kernel 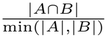 and clip negative eigenvalues as necessary.

4 Due to CDR clustering and epitope consensus criteria, this is not equivalent to the raw top ranking of the sequence pool.

5 The benchmark manuscript reports results for Top 24.

6 The epitope Vendi score is analogous to the effective rank of the epitogram.

7 https://github.com/Biohub/esm/blob/main/cookbook/tutorials/binder_design.py.

